# A ubiquitin switch sensor communicates amino acid availability to mitochondria

**DOI:** 10.64898/2026.12.12.773590

**Authors:** Rumi Sherriff, Srividya Chandrasekhar, Zhi Yang, Naohiro Kuwayama, Michael Heider, Clara Hipp, Rachael Mcminimy, Brandon Tu, Lilian Phu, Christopher Rose, Gloria A. Brar, Michael Rapé

## Abstract

Tissue formation and homeostasis require that cells constantly monitor amino acids and adjust critical biosynthetic processes to their availability. While sensors for cytoplasmic amino acid use have become increasingly well understood, it remains unknown whether cells independently communicate amino acid levels to organelles with distinct metabolic requirements. Here, we report a ubiquitin switch that specifically senses the amino acid leucine to couple nutrient supplies to mitochondrial function. This switch centers on RNF187/TRIM44, a suicide E3 ligase inhibitor that is continually replenished by translation from a leucine-encoding CUG start codon. Declining leucine levels inhibit CUG-dependent translation, thereby depleting RNF187/TRIM44 and unleashing the E3 ligase CUL2^FEM1B^ to sustain electron transport chain activity and mitochondrial integrity during metabolic stress. Cells therefore use distinct mechanisms to relay amino acid availability to either cytosolic or mitochondrial effectors, revealing a compartmentalized logic of nutrient sensing that reflects the basic organization of eukaryotic cells.

## Introduction

Cells continuously monitor crucial metabolites to adjust their biosynthetic programs to changing nutrient environments ^1–3^. Of particular importance are amino acids, which support protein and metabolite synthesis while also acting as central nutrient signals ^4^. Illustrating this important role, the branched chain amino acids leucine, isoleucine and valine not only provide building blocks for proteins but also supply carbon for oxidative metabolism and lipid synthesis, donate nitrogen for glutamate and glutathione production, and modulate pivotal growth signaling pathways ^5,6^. Mutations that disrupt branched chain amino acid metabolism curb mitochondrial function and have been linked to severe neurological and cardiac disorders ^7–9^.

Previous work revealed conserved pathways that monitor amino acid levels and communicate this information to effectors controlling cytoplasmic processes. Amino acid depletion, for example, impairs tRNA charging and activates the kinase GCN2, which suppresses bulk protein synthesis while promoting adaptive programs that increase amino acid uptake and synthesis ^10–13^. This indirect sensing is complemented by sentinel proteins, such as the Sestrins, SAR1B, or CASTOR, that directly engage specific amino acids and in turn undergo conformational changes that ultimately result in activation of the mTORC1 kinase to promote protein synthesis and cell growth ^14–23^. Together, these signaling mechanisms are critical for synchronizing cell growth and survival with dynamic nutrient supplies.

While cytoplasmic amino acid sensing has become increasingly well understood, it remains unclear whether cells also communicate amino acid levels to organelles with specialized metabolism. These include mitochondria, which rely on amino acids for protein synthesis, tricarboxylic acid cycle anaplerosis, and production of co-factors and reducing equivalents used by the electron transport chain (ETC) ^2,24–28^. Organelle-specific metabolomics showed that mitochondria maintain amino acid pools distinct from those in the cytoplasm ^29^, enabling a unique response to amino acid scarcity: rather than inhibiting protein synthesis, mitochondria initially bolster translation to preserve ETC activity and organellar integrity ^30,31^. However, the capacity of mitochondria to buffer amino acid fluctuations is limited, and persistent dysregulation of amino acid metabolism compromises respiration and leads to neurodevelopmental disorders ^32–35^. These observations implied that cells must be able to relay dynamic changes in amino acid levels to mitochondria, but the molecular basis for such compartment-centric nutrient sensing remains poorly understood.

Here, we report a ubiquitin switch that senses the amino acid leucine and specifically communicates this information to mitochondria. Central to this regulation is the RNF187/TRIM44 heterodimer that inhibits the mitochondria-associated E3 ligase CUL2^FEM1B^, but in the process is rapidly degraded itself. Under leucine-replete conditions, RNF187 is constantly re-synthesized through a leucine-encoding CUG start codon. When leucine levels fall, CUG-dependent RNF187 translation declines and CUL2^FEM1B^ is activated to preserve ETC function, mitochondrial integrity, and cellular fitness. Our findings reveal that cells independently sense leucine for cytoplasmic and mitochondrial use, uncovering a compartmentalized structure of nutrient sensing that mirrors the basic organization of eukaryotic cells.

## Results

### Genetic interactions between ETC regulation and leucine catabolism

As central biosynthetic hubs, mitochondria must be regulated through signaling networks that detect available nutrient resources ^2,36^. One potential candidate mediating such regulation is the E3 ubiquitin ligase CUL2^FEM1B^, which controls electron transport chain (ETC) assembly and function ^37–40^. However, whether CUL2^FEM1B^ activation is coordinated with metabolic supplies is still unknown. To address this question, we focused on acute myeloid leukemia cells that depend on high mitochondrial activity for survival ^41^ and performed genome-wide synthetic lethality screens that compared the effects of gene inactivation in *WT* or *ΔFEM1B* backgrounds. These screens uncovered synthetic lethal interactions between *FEM1B* and multiple metabolic regulators of the amino acid leucine (**Fig. 1a, b**), which we validated using cell competition approaches (**Extended Data Fig. 1a**). The dependency on enzymes of leucine metabolism was selective, as *ΔFEM1B* cells did not show increased sensitivity to the deletion of genes involved in the uptake or breakdown of any other amino acid (**Fig. 1c**).

**Figure 1:**
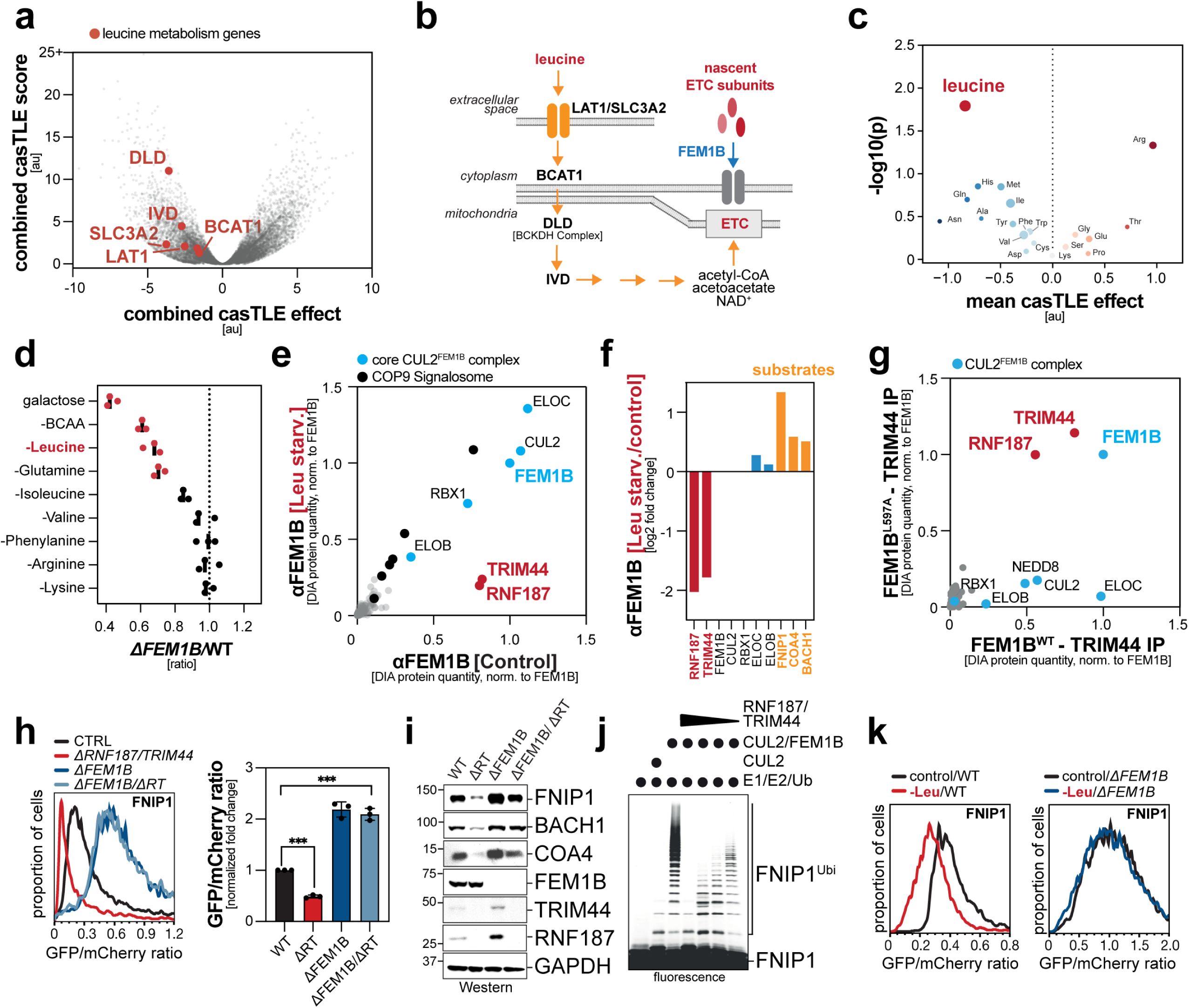
RNF187/TRIM44 is a leucine-sensitive inhibitor of the E3 ligase CUL2^FEM1B^. **a.** Transporters and catabolic enzymes of the amino acid leucine show synthetic lethality with deletion of *FEM1B* in AML cells dependent on mitochondrial function. Whole genome CRISPR screens were performed and analyzed in either WT or *ΔFEM1B* cells as described ^41^. **b.** Overview of the function of leucine uptake and metabolism genes identified as genetic interactors with *FEM1B*. CUL2^FEM1B^ also controls ETC assembly through modulation of mitochondrial protein import ^38^. **c.** Enzymes for leucine uptake and metabolism show the most pronounced synthetic lethality with *FEM1B* deletion. **d.** *ΔFEM1B* cells are sensitive to depletion of branched chain amino acids, and specifically leucine, while showing reduced sensitivity for loss of other essential amino acids. Culturing *WT* and *ΔFEM1B* cells in galactose media, a condition that requires cells to use the ETC for ATP production, served as a positive control ^38^. Cell fitness was determined by co-culturing GFP-labeled *WT* and mCherry-labeled *ΔFEM1B* cells, and the cell ratio was determined by flow cytometry after 12d of co-culture. Datapoints represent n=3 biological replicates. **e.** RNF187 and TRIM44 are leucine-sensitive interactors of FEM1B. Endogenously FLAG-tagged FEM1B (^3xFLAG^FEM1B) was immunoprecipitated from 293T cells that were cultured in either replete or Leu-deprived media for 12h, and binding partners were identified by mass spectrometry. Core CUL2^FEM1B^ subunits are shown in blue; RNF187 and TRIM44 are show in red. **f.** Comparison of RNF187/TRIM44, CUL2^FEM1B^, and substrate engagement in endogenous FEM1B affinity-purification and mass spectrometry experiments upon leucine starvation from Fig. 1e. **g.** RNF187 and TRIM44 engage CUL2^FEM1B^ predominantly through FEM1B, and other proteins are not found in these complexes. Sequential affinity-purifications of ^FLAG^FEM1B and TRIM44^HA^, or ^FLAG^FEM1B^L597A^ and TRIM44^HA^, were analyzed by mass spectrometry. FEM1B^L597A^ is unable to bind CUL2-Elongin B/Elongin C complexes and therefore serves as a control to identify proteins primarily interacting with FEM1B. **h.** Deletion of *RNF187*/*TRIM44* destabilizes CUL2^FEM1B^-substrates in an E3 ligase-dependent manner. The stability of the established CUL2^FEM1B^-substrate FNIP1 was measured by flow cytometry. Quantification of median fluorescence intensity ratios (MFI) from *n*=3 independent experiments is shown to the right. **i.** Deletion of *RNF187* and *TRIM44* (*ΔRT*) decreases the abundance of endogenous CUL2^FEM1B^ substrates FNIP1, COA4, and BACH1, as detected by Western blotting. Similar results in *n*=2 independent experiments. **j.** RNF187 and TRIM44 inhibit CUL2^FEM1B^ *in vitro*. A TAMRA-labeled FNIP1 degron peptide was incubated with NEDD8-modified CUL2^FEM1B^ and increasing concentrations of RNF187/TRIM44 complexes. FNIP1 ubiquitylation was visualized after SDS-PAGE by fluorescence imaging. Similar results in *n*=3 independent experiments. **k.** Leucine depletion stimulates CUL2^FEM1B^ substrate degradation. Stability of a FNIP1 stability reporter was measured by flow cytometry. FNIP1 stability was analyzed either in *WT* (left panel) or *ΔFEM1B* cells (right panel) that had been cultured in replete or Leu-depleted media for 8h prior to measurement, as indicated.

Consistent with the genetic interactions identified in our screen, *ΔFEM1B* cells were highly sensitive to the withdrawal of leucine itself (**Fig. 1d**). *ΔFEM1B* cells were similarly dependent on the amino acid glutamine, which provides carbon for the TCA cycle and supports oxidative phosphorylation ^42^. By contrast, *ΔFEM1B* cells were much less sensitive to deprivation of other amino acids, including arginine, whose availability is monitored through allosteric sensors upstream of mTORC1 (**Fig. 1d**). Together, these findings suggested that the activity of CUL2^FEM1B^ as a central mitochondrial regulator might be coupled to the availability of a specific amino acid, leucine.

Intriguingly, leucine is one of only three amino acids whose levels are monitored by cytosolic sensors ^23^. It is bound by Sestrins and SAR1B, which couple leucine availability to mTORC1-dependent protein synthesis and cell growth ^14,15,23^. After being imported into mitochondria via SLC25A44 ^43^, leucine plays additional roles by supplying nitrogen for glutathione synthesis or carbon for oxidative metabolism ^5,6,44,45^. Mutations that dysregulate leucine metabolism, such as inactivation of the synthetic lethal hit *DLD*, impair mitochondrial respiration and cause severe neurodevelopmental syndromes with limited treatment options ^8,46,47^. These observations had long suggested that cells may need to couple leucine availability to mitochondrial function, and our screens indicated that this regulation might involve the E3 ligase CUL2^FEM1B^.

### Leucine-dependent inhibition of CUL2^FEM1B^

To assess whether changes in leucine abundance directly impact CUL2^FEM1B^, we immunoprecipitated endogenous FEM1B from either leucine-replete or starved cells and determined binding partners by mass spectrometry. Leucine deprivation strongly reduced the association of FEM1B with two poorly characterized proteins, RNF187 and TRIM44 (**Fig. 1e, f; Extended Data Fig. 1b**), while increasing recognition of its ubiquitylation substrates COA4, BACH1, and FNIP1 (**Fig. 1f**). We confirmed the association of endogenous RNF187 and TRIM44 with FEM1B by immunoprecipitation coupled to Western blotting (**Extended Data Fig. 1c**). The specificity of this interaction was underscored by neither RNF187 nor TRIM44 interacting with the close FEM1B-homolog FEM1A (**Extended Data Fig. 1d**). Remarkably, RNF187 and TRIM44 engaged FEM1B at levels comparable to core E3 ligase components, such as CUL2, and approximately 500-fold more efficiently than canonical substrates (**Fig. 1e; Extended Data Fig. 1e**). Sequential affinity-purifications showed that RNF187 and TRIM44 form a discrete complex with CUL2^FEM1B^ that does not contain additional components (**Fig. 1g**). Thus, a drop in leucine levels causes the specific loss of two abundant interactors, RNF187 and TRIM44, from CUL2^FEM1B^.

Their efficient binding to FEM1B suggested that RNF187 and TRIM44 are regulators, rather than canonical substrates, of CUL2^FEM1B^. To test this hypothesis, we generated *ΔRNF187*/*ΔTRIM44* (*ΔRT*) cells and found that deletion of both genes strongly improved substrate binding and degradation through CUL2^FEM1B^ (**Fig. 1h; Extended Data Fig. 1f-h**). Endogenous CUL2^FEM1B^ targets were accordingly depleted in *ΔRT* cells, which was dependent on *FEM1B* and Cullin RING ligase activity (**Fig. 1i; Extended Data Fig. 1i**). Overexpression of RNF187 and TRIM44 had the opposite effect and stabilized CUL2^FEM1B^-targets (**Extended Data Fig. 1j**), and recombinant RNF187 and TRIM44 prevented substrate recognition and ubiquitylation by CUL2^FEM1B^ in a dose-dependent manner (**Fig. 1j; Extended Data Fig. 1k**). We conclude that RNF187 and TRIM44 are inhibitors of CUL2^FEM1B^ that are released during leucine stress. Supporting this interpretation, acute leucine deprivation phenocopied *RNF187*/*TRIM44* deletion and improved CUL2^FEM1B^ substrate degradation (**Fig. 1k; Extended Data Fig. 1l, m**).

RNF187 and TRIM44 had previously been implicated in cell cycle control, immune regulation, and proteostasis ^48–53^, and their dysregulation may contribute to cancer and developmental disease ^53,54^. TRIM44 contains Zinc finger, B-box, and coiled coil domains, whereas RNF187 possesses RING-, B-box, and coiled coil domains, leading to their classification as deubiquitylase and E3 ligase, respectively (**Fig. 2a**). Our findings suggested that RNF187 and TRIM44 control CUL2^FEM1B^ activity dependent on leucine availability, raising the possibility that these proteins are also metabolic regulators connecting amino acid levels to mitochondrial function.

**Figure 2:**
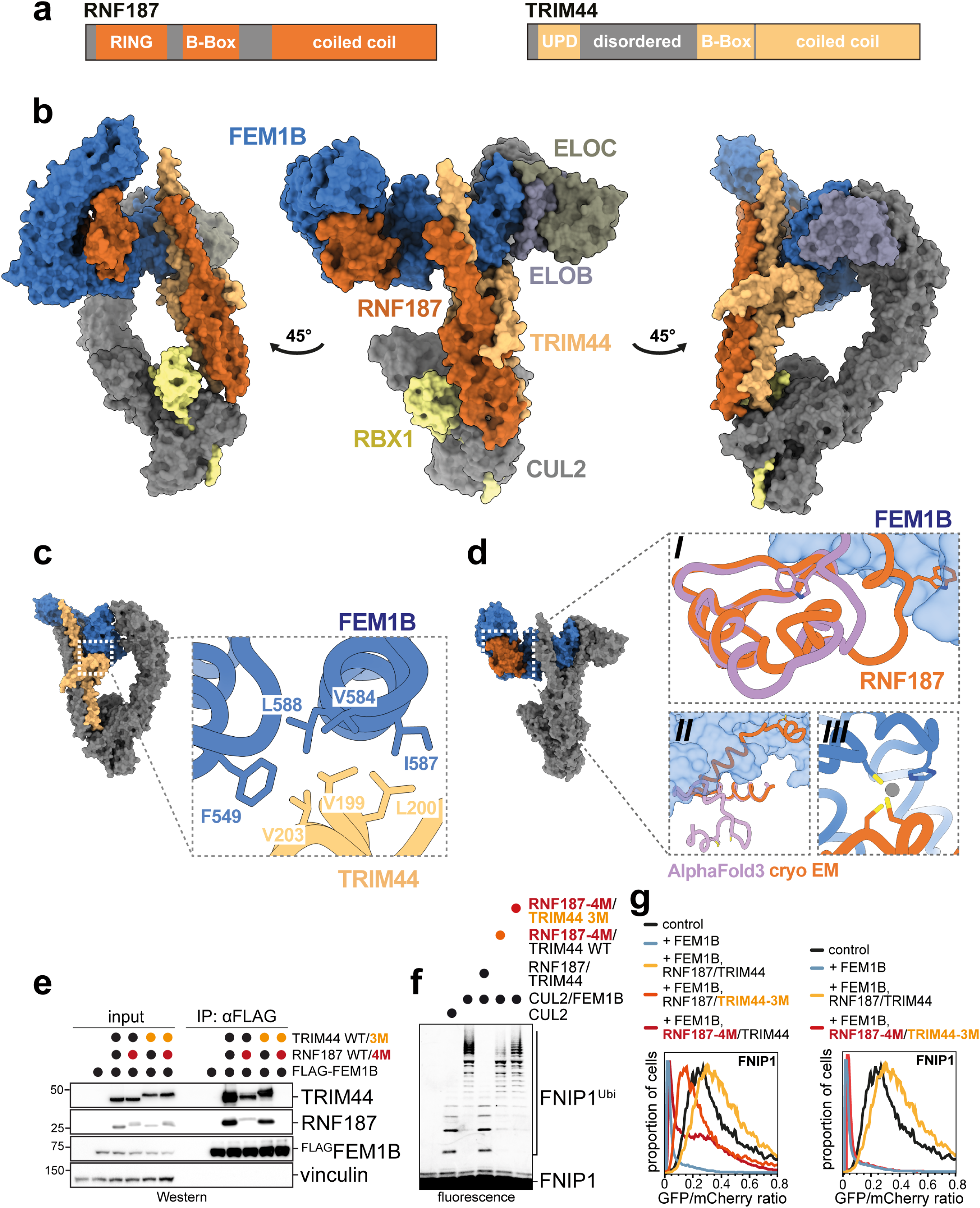
Structural basis of CUL2^FEM1B^ inhibition by RNF187/TRIM44. **a.** Domain structure of RNF187 (*left*) and TRIM44 (*right*). The disordered region in TRIM44 between the ubiquitin protease domain (UPD) and the B-box was exchanged with a shorter G/S-linker to produce TRIM44^ΔIDR^ for reconstitution and structural analysis. **b.** Cryo-EM structure of RNF187/TRIM44-bound CUL2^FEM1B^. The purified complex also contained the mitochondrial anchor of CUL2^FEM1B^, TOM20. RNF187 and TRIM44 are shown in dark and light orange, respectively; FEM1B is shown in blue. TOM20 was resolved at lower resolution and is not shown in this model. **c.** TRIM44 binds FEM1B at the FEM1B-dimerization interface known to be required for effective substrate modification *in trans* ^41^. Inset shows hydrophobic residues required to mediate the TRIM44-FEM1B interaction. TRIM44 is shown in mustard, FEM1B is shown in blue. **d.** The RING- and B-box motifs of RNF187 block all canonical degron recognition sites in the substrate-binding groove of FEM1B. The insets show zoom-ins of (***i***) the RNF187 RING-domain extruding W57 to block the aromatic degron recognition motif in FEM1B; (***ii***) the B-box undergoing a dramatic reorganization that blocks the R126 residue in FEM1B that is required for C-end degron recognition; and (***iii***) the remainder of the B box forming an intermolecular Zinc finger blocking the reductive stress substrate-binding C186 in FEM1B. RNF187, as seen in our cryo-EM structure, is shown in orange; AlphaFold models of RNF187 are shown in purple; and FEM1B is shown in blue. **e.** RNF187/TRIM44 bind FEM1B in a multivalent fashion. ^FLAG^FEM1B was affinity-purified from cells also expressing either WT or variant RNF187 and TRIM44. RNF187-4M [W57A, D101R, C105S, C108S] contains four mutations that disrupt all key interactions between the RNF187 RING- and B-box motifs with FEM1B; TRIM44-3M [V199A, L200A, V203A] contains three mutations at the interface with FEM1B. Binding to FEM1B was shown by gel electrophoresis and Western blotting. Similar results in *n*=2 independent experiments. **f.** Mutation of FEM1B-binding sites in RNF187 and TRIM44 disrupts the ability of RNF187/TRIM44 to inhibit CUL2^FEM1B^ substrate ubiquitylation *in vitro*, as shown for a TAMRA-labeled FNIP1 degron peptide after SDS-PAGE and fluorescence imaging. Similar results in *n*=2 independent experiments. **g.** Combined mutation of the FEM1B-binding sites in RNF187 and TRIM44 abolishes the ability of RNF187/TRIM44 to inhibit CUL2^FEM1B^-dependent substrate degradation in cells. Single mutation of either RNF187 or TRIM44 results only in a partial inhibitory effect. Stability of the established CUL2^FEM1B^-substrate FNIP1 was measured by flow cytometry, as described above. Similar results in *n*=3 independent experiments.

### Structural basis of CUL2^FEM1B^ inhibition

To understand how leucine impacts the interaction of RNF187 and TRIM44 with CUL2^FEM1B^, we determined the cryogenic electron microscopy (cryo-EM) structure of the E3 ligase-inhibitor complex. We first replaced a charged disordered region in TRIM44 with a shorter linker (TRIM44^ΔIDR^) to enable purification. Having ensured that TRIM44^ΔIDR^ retained its ability to inhibit CUL2^FEM1B^ (**Extended Data Fig. 2a**), we reconstituted the complex composed of RNF187, TRIM44^ΔIDR^, CUL2^FEM1B^, and its mitochondrial anchor TOM20, and obtained its cryo-EM structure at a global resolution of 3.9Å (**Fig. 2b; Extended Data Fig. 2b, c; Extended Data Fig. 3; Supplementary Table 1**). This structure showed that RNF187 and TRIM44 form an elongated heterodimer that engages CUL2^FEM1B^ at multiple sites: the globular domains of RNF187 and TRIM44 bind FEM1B through residues known to mediate substrate recognition and E3 ligase dimerization, while their coiled-coils extend along the entire length of CUL2 to contact the E3 ligase active site formed by RBX1 (**Fig. 2b**). Indicative of structural flexibility, neither TOM20 nor the amino-terminal zinc finger domain of TRIM44 were well resolved in this structure.

TRIM44 engages the underside of FEM1B’s carboxy-terminal ankyrin repeats using hydrophobic residues in its B-box (**Fig. 2c**). The corresponding surface of FEM1B mediates catalytically important E3 ligase dimerization ^41^, and TRIM44 would clash with recognition of the second FEM1B protomer (**Extended Data Fig. 2d**). RNF187/TRIM44-bound CUL2^FEM1B^ accordingly adopts a monomeric configuration (**Fig. 2b**). To assess if TRIM44 drives monomerization, we purified CUL2^FEM1B^-TOM20 bound to the RNF187 RING domain, but lacking TRIM44 (**Extended Data Fig. 2e**), and obtained its structure at an overall resolution of 3.3Å (**Extended Data Fig. 2f**). The complex formed in the absence of TRIM44 was dimeric and resembled substrate-bound structures (**Extended Data Fig. 2f**). E3 ligase dimerization was mediated by the same FEM1B residues that engaged TRIM44 (**Fig. 2c; Extended Data Fig. 2g, h**), and their mutation strongly impeded CUL2^FEM1B^-substrate degradation (**Extended Data Fig. 2i**). These findings indicated that TRIM44 inhibits CUL2^FEM1B^ through an allosteric mechanism that forces the E3 ligase into a monomeric state incompatible with efficient substrate modification.

RNF187 complements TRIM44 by blocking access to every degron-recognition site within the substrate-binding groove of FEM1B (**Fig. 2d**). Compared to AlphaFold models of the isolated protein, RNF187 extrudes the linchpin loop of its RING domain to dock a tryptophan residue (W57) into the aromatic substrate-binding pocket of FEM1B (**Fig. 2d*I*)**. This structural change disrupts the E2-binding site in the RNF187 RING domain. RNF187 also possesses a linchpin alanine (A53) that is incompetent in promoting ubiquitin transfer ^55^, indicating that RNF187 is a pseudo-E3 ligase acting as CUL2^FEM1B^ inhibitor but not a ubiquitylation enzyme. The B-box of RNF187 shows a similar divergence from its AlphaFold model. The entire motif unravels to form a long α-helix that docks into a hydrophobic pocket adjacent to FEM1B’s substrate-binding groove (**Fig. 2d*II***). Accommodating this helix requires an outward movement of the amino-terminal ankyrin repeats of FEM1B by ∼20° relative to substrate-bound conformations (**Extended Data Fig. 4a, b**). At its C-terminal end, RNF187-D101 forms a salt bridge with FEM1B-R126 and blocks the key residue required for recognition of C-end degrons and pseudosubstrate inhibitors (**Extended Data Fig. 4b**). The remainder of the B-box engages the same C186 residue of FEM1B that recruits reductive-stress substrates (**Fig. 2d*III*)**. Mimicking recognition of such substrates ^40^, RNF187-C105/C108 and FEM1B-C186/H218 coordinate a molecular glue-like zinc ion at their interface, thereby forming an intermolecular C2CH zinc finger (**Fig. 2d*III*; Extended Data Fig. 4c, d**). Thus, RNF187 shields all degron-recognition surfaces in the substrate-binding groove of FEM1B and thereby inhibits CUL2^FEM1B^ through a competitive mechanism. In line with this notion, recombinant RNF187/TRIM44 impaired degron recognition by FEM1B in a dose-dependent manner (**Extended Data Fig. 4e**).

Mutational studies validated these interaction surfaces. Inactivation of the degron-blocking sites in RNF187 (W57A/D101R/C105S/C108S; referred to as RNF187-4M) impaired the interaction of RNF187/TRIM44 with FEM1B, and additional mutation of the dimerization-blocking motif in TRIM44 (V199A/L200A/V203A; TRIM44-3M) abolished residual inhibitor binding (**Fig. 2e**). The same mutations eliminated the capacity of RNF187/TRIM44 to inhibit CUL2^FEM1B^ substrate recognition, ubiquitylation and degradation (**Fig. 2f, g; Extended Data Fig. 4e**). Individual mutation of RNF187 or TRIM44 had weaker effects on CUL2^FEM1B^ binding and substrate stabilization (**Fig. 2e, f**), which implied that RNF187/TRIM44 engages FEM1B in a multivalent fashion. Zinc chelation with TPEN phenocopied the effects of mutating RNF187-C105/C108 onto FEM1B-binding and CUL2^FEM1B^-inhibition (**Extended Data Fig. 4f, g**). TPEN was also sufficient to prevent binding of an RNF187 B-box peptide to FEM1B (**Extended Data Fig. 4h**), which confirmed the contribution of zinc to complex formation. Disrupting the spatial arrangement of RNF187 modules by mutating its bridging helix similarly blunted FEM1B-binding and CUL2^FEM1B^ inhibition (**Extended Data Fig. 4i, j**). RNF187/TRIM44 therefore inhibits CUL2^FEM1B^ through complementary competitive and allosteric mechanisms that depend on multivalent E3 ligase engagement. Rather than acting as E3 ligase or deubiquitylase, RNF187 and TRIM44 repurpose ubiquitin-system domains to assemble an effective CUL2^FEM1B^ inhibitor.

### RNF187 is a suicide E3 ligase inhibitor

Albeit limited by resolution, our structures did not reveal binding of leucine to RNF187/TRIM44 or CUL2^FEM1B^, and leucine did not impact the ability of RNF187/TRIM44 to inhibit CUL2^FEM1B^ *in vitro* (**Extended Data Fig. 5a**). Thus, RNF187/TRIM44 likely responds to changes in leucine availability through a mechanism that is distinct from allosteric sensors. We noted that the coiled coils of RNF187 and TRIM44 extend towards the active site of CUL2^FEM1B^, where they dock against the RING domain of RBX1 (**Fig. 3a**). In this manner, RNF187 dislodges RBX1 from its position in inactive CUL2^FEM1B^ into an open conformation resembling active Cullin-RING E3 ligases ^56^ (**Extended Data Fig. 5b**). Modeling a ubiquitin-charged E2 enzyme into this structure placed two pairs of RNF187 lysines, K169/170 and K223/224, towards the E2 active site (**Fig. 3b**), suggesting that RNF187 might be poised for ubiquitylation by the same E3 ligase that it restrains. Reminiscent of the p53 transcription factor ^57^, RNF187 could therefore be constantly turned over to establish a dynamic circuit that is sensitive to acute changes in amino acid concentrations.

**Figure 3:**
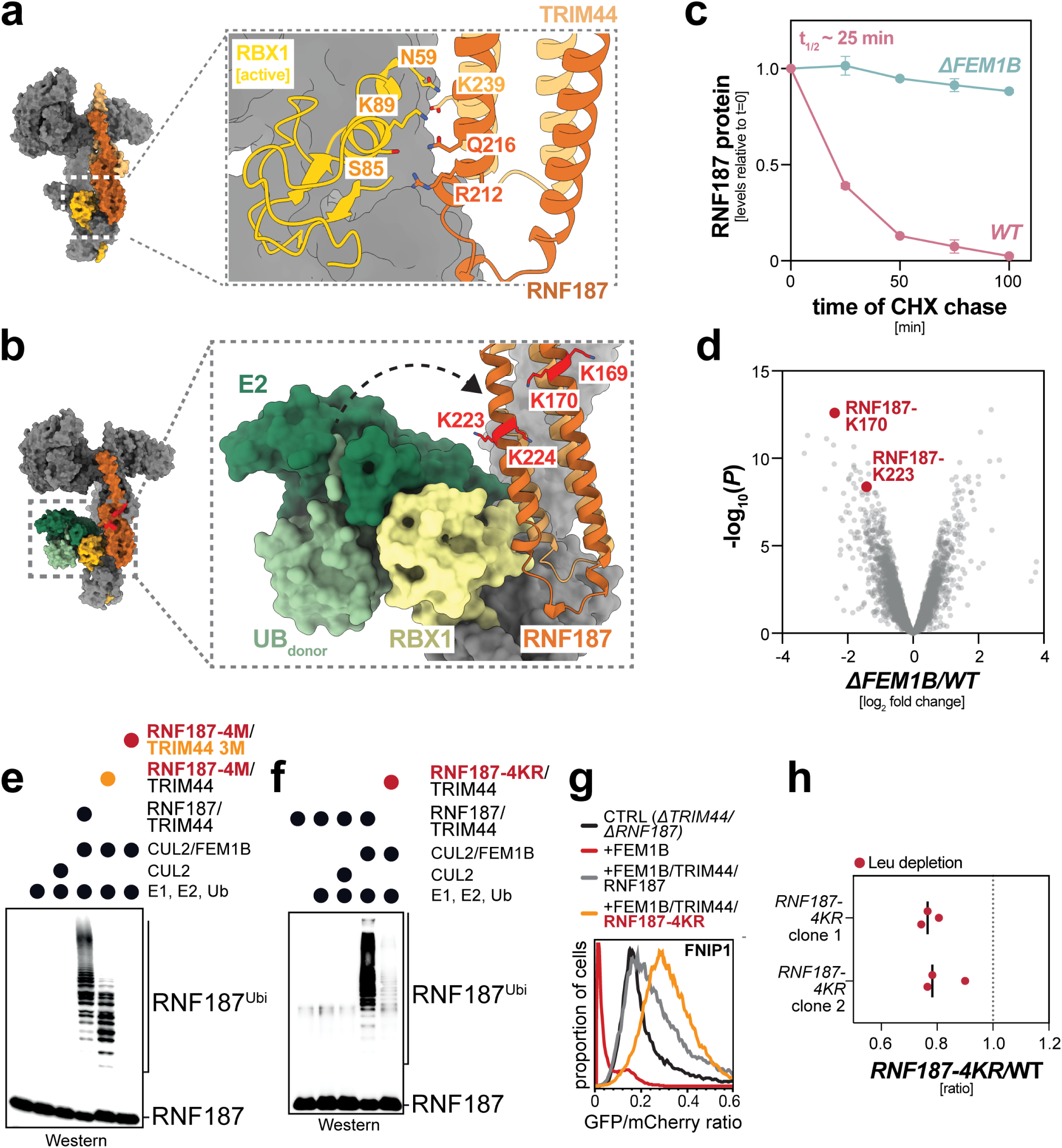
RNF187/TRIM44 is a suicide inhibitor of CUL2^FEM1B^. **a.** The coiled coils of RNF187 and TRIM44 extend along CUL2 and dock against the RBX1 subunit of CUL2^FEM1B^. Interacting residues are shown in the right inset. **b.** Docking of RNF187/TRIM44 against RBX1 orients four Lys residues on RNF187 towards the active site of a RBX1-bound E2 enzyme, UBE2R1. Ubiquitin-charged UBE2R1 was modeled into our structure by aligning previously published UBE2R1-bound RBX1 [PDB: 8PQL] with RBX1 in the RNF187/TRIM44-bound CUL2^FEM1B^. **c.** RNF187 is rapidly degraded in a CUL2^FEM1B^-dependent manner. Endogenous RNF187 was detected by Western blotting in *WT* (pink) and *ΔFEM1B* (turquoise) cells after cycloheximide addition to prevent new protein synthesis. Datapoints represent mean +/- S.E.M. of *n*=2 independent experiments. **d.** K170 and K223 of RNF187 are major CUL2^FEM1B^-dependent ubiquitylation sites in cells. Ubiquitylation sites were determined in either *WT* or *ΔFEM1B* cells using diGlyGly proteomics of whole cell lysates, n=3 biological replicates. **e.** RNF187 is ubiquitylated by NEDD8-modified recombinant CUL2^FEM1B^ in a manner dependent on RNF187- and TRIM44-binding to FEM1B. Modification of RNF187 was visualized by Western blotting. **f.** RNF187 is ubiquitylated by NEDD8-modified recombinant CUL2^FEM1B^ in a manner dependent on the four RNF187 Lys residue exposed to the active site of ubiquitin-charged E2, as determined by our cryo-EM structure. RNF187-4KR: K169/170/223/224R. **g.** RNF187^4KR^ is a more potent CUL2^FEM1B^ inhibitor when co-expressed with TRIM44 in cells. FNIP1 degradation was induced by FEM1B overexpression. As indicated, either wt-RNF187/TRIM44 or RNF187^4KR^/TRIM44 complexes were co-expressed. FNIP1 stability was assessed by flow cytometry. Similar results in *n*=3 independent experiments. **h.** Cells expressing *RNF187^4KR^* from the endogenous *RNF187* loci are sensitive to depletion of leucine, akin to loss of *FEM1B*. Cell fitness was determined by co-culturing GFP-labeled WT and mCherry-labeled *RNF187^4KR^* cells, and the cell ratio was determined by flow cytometry. Datapoints represent n=3 biological replicates.

Consistent with this notion, RNF187 ranks among the most unstable proteins in human cells ^58^, and its rapid degradation was dependent on CUL2^FEM1B^ (**Fig. 3c; Extended Data Fig. 5c, d**). Global ubiquitin remnant proteomics identified RNF187-K170 and -K223 as major CUL2^FEM1B^-dependent ubiquitylation sites (**Fig. 3d**), which matches the lysines positioned towards the E2 enzyme in our structures. CUL2^FEM1B^ ubiquitylated RNF187 *in vitro*, which required intact interfaces between RNF187 and TRIM44 with FEM1B (**Fig. 3e**). Mutation of K169/170 and K223/224 to generate RNF187^4KR^ abolished this ubiquitylation (**Fig. 3f**) and stabilized RNF187 in cells (**Extended Data Fig. 5e, f**). Once RNF187 was removed, TRIM44 was released from CUL2^FEM1B^ in a E3 ligase-dependent manner (**Extended Data Fig. 5h**). Thus, RNF187/TRIM44 is a suicide E3 ligase inhibitor whose key subunit RNF187 is degraded through the same ubiquitylation enzyme that it restrains, CUL2^FEM1B^.

Importantly, the ubiquitylation-resistant RNF187^4KR^ inhibited the degradation of canonical CUL2^FEM1B^ substrates more efficiently than wildtype-RNF187 (**Fig. 3g**), and cells that expressed RNF187^4KR^ from the endogenous *RNF187* loci showed CUL2^FEM1B^ substrate accumulation (**Extended Data Fig. 5g**). Reminiscent of *FEM1B* deletion, cells that solely expressed RNF187^4KR^ were sensitive to leucine deprivation (**Fig. 3h**). We conclude that cells rely on RNF187 turnover for efficient CUL2^FEM1B^ substrate degradation and amino acid sensing. It is important to note that RNF187 is a primarily a suicide inhibitor, and not a substrate, of CUL2^FEM1B^: while RNF187 depletion destabilized CUL2^FEM1B^-substrates, even the loss of abundant canonical substrates did not have this effect (**Extended Data Fig. 5i**).

### RNF187 senses leucine through CUG-dependent translation

To balance degradation of the suicide inhibitor, cells must constantly produce new RNF187 protein. Given that RNF187 is so unstable and re-synthesis must be very efficient, we were intrigued that RNF187 mRNA translation was predicted to initiate at a conserved CUG start codon, rather than a canonical AUG that drives the synthesis of most human proteins (**Fig. 4a**). CUG start codons are thought to support translation initiation much less efficiently than AUG and typically produce protein isoforms that are synthesized along much more abundant AUG-dependent variants ^59–61^. Most intriguingly, however, CUG typically encodes for leucine and thus for the same amino acid that is sensed by RNF187/TRIM44.

**Figure 4:**
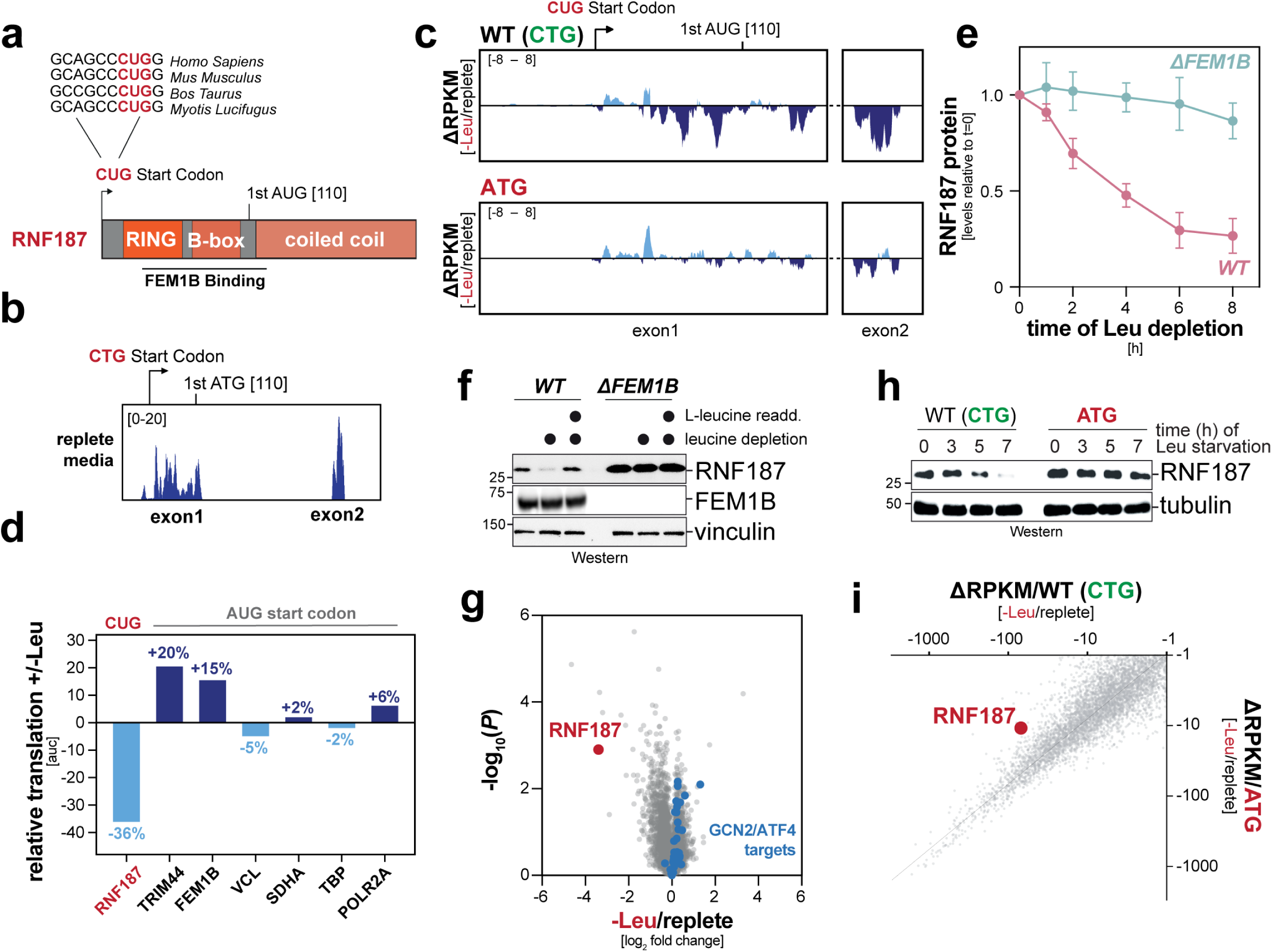
RNF187 is replenished by leucine-sensitive, CUG-dependent mRNA translation. **a.** Sequence of RNF187 indicates a conserved CUG start codon. The first in-frame AUG occurs downstream of the CUG and would create a truncated protein lacking all FEM1B binding motifs. **b.** Ribosome profiling shows that RNF187 translation initiates at the CUG start codon, and not at the first AUG. **c.** Ribosome profiling shows that WT(CTG) RNF187 translation is inhibited by leucine starvation, whereas translation of *RNF187-AUG* mRNA is much less sensitive to the same conditions. Differential ribosome profiling across the RNF187 locus is shown for cells that were either transferred to Leu-free media for 3h or kept in replete media (-Leu/replete). **d.** Ribosome profiling of WT cells shifted to leucine-free medium for 3 h, shown as the percentage change in RNF187 ribosome footprint abundance relative to leucine-replete cells. A comparison to AUG-dependent ribosome footprint abundance is shown on the right (FEM1B, TRIM44, or housekeeping genes). **e.** Leucine deprivation depletes the RNF187 protein dependent on *FEM1B*. *WT* or ΔFEM1B cells were switched from replete to Leu-depleted culture medium, and RNF187 protein levels were determined by Western blotting. Datapoints represent mean +/- S.E.M. of *n*=2 independent experiments. **f.** RNF187 protein is reduced upon leucine depletion, but restored upon re-addition of L-Leu, as detected by Western blotting. *ΔFEM1B* cells are unable to degrade RNF187 in response to leucine depletion. Similar results in *n*=3 independent experiments. **g.** RNF187 is one of the most sensitive proteins in human cells to leucine depletion. Cells were either switched to Leu-depleted media for 8h or retained in replete media, and protein abundance was determined by whole cell proteomics using data-independent acquisition (DIA) mass spectrometry, *n*=3 biological replicates. **h.** Changing the CTG start codon to ATG prevents downregulation of RNF187 protein upon leucine depletion. *WT* cells (with CUG-initiated RNF187) or *RNF187-ATG* cells were switched to leucine-free media, and RNF187 levels were determined by Western blotting. Similar results in *n*=3 independent experiments and observed independently for two *RNF187-ATG* edited clones. **i.** Global ribosome profiling shows that RNF187-AUG is much less responsive to leucine starvation than wt-RNF187-CUG. Only mRNAs whose translation is downregulated are shown.

Ribosome profiling confirmed initiation of RNF187 translation at its CUG start codon, and not at the first in-frame AUG that would produce a truncated variant devoid of all FEM1B interaction motifs (**Fig. 4a, b**). This AUG-initiated RNF187 isoform could not be detected in cells even after proteasome inhibition (**Extended Data Fig. 6a**), suggesting that RNF187 synthesis primarily initiates at the CUG. Previous work had shown that cells can read out CUG start codons using Leu-charged tRNA_Leu_ ^62^. Acute leucine depletion accordingly strongly reduced RNF187 translation from its CUG start codon (**Fig. 4c, d**), an effect also seen for other CUG-initiated mRNAs (**Extended Data Fig. 6b**). By contrast, leucine depletion neither affected the levels of RNF187 mRNA (**Extended Data Fig. 6c**), nor did it reduce the translation of TRIM44, FEM1B or housekeeping mRNAs that depend on AUG start codons (**Fig. 4d; Extended Data Fig. 6d**). Translation of mRNAs under control of the integrated stress response was upregulated under these conditions, which confirmed the efficiency of leucine depletion (**Extended Data Fig. 6e**).

In line with the reduced translation of RNF187 mRNA, leucine deprivation strongly decreased the abundance of the RNF187 protein (**Fig. 4e, f**; **Extended Data Fig. 6f**). The loss of RNF187 in response to acute leucine scarcity was more dramatic than for almost any other human protein (**Fig. 4g**). RNF187 levels were restored by addition of L-leucine, but not D-leucine that is not recognized by amino-acyl tRNA synthetases and cannot sustain mRNA translation (**Fig. 4f; Extended Data Fig. 6g**). Starvation of other amino acids had much weaker effects on RNF187 abundance (**Extended Data Fig. 6f**), which highlights that RNF187 loss is not a general consequence of amino acid starvation but rather a specific response to leucine scarcity. Importantly, RNF187 depletion upon leucine starvation required turnover through CUL2^FEM1B^ (**Fig. 4e, f; Extended Data Fig. 6g**), indicating that constitutive degradation amplifies leucine-dependent changes in the efficiency of RNF187 mRNA translation.

To assess the importance of its non-canonical start codon, we replaced the CUG at the endogenous *RNF187* loci with AUG (**Extended Data Fig. 6h**). Although AUG usually supports translation initiation more efficiently than CUG ^59–61^, ribosome profiling performed under leucine-replete conditions showed a similar pattern of RNF187 translation in CUG-to-AUG cells and RNF187 protein levels were unchanged (**Fig. 4h; Extended Data Fig. 6i**). Thus, the identity of the RNF187 start codon is not important under nutrient-replete conditions. Strikingly, however, start codon identity became critical during amino acid stress: whereas leucine starvation strongly inhibited RNF187 mRNA translation in wildtype cells, this response was sharply blunted in CUG-to-AUG cells (**Fig. 4c, i**), and the loss of RNF187 protein during leucine starvation was markedly delayed (**Fig. 4h**). Translation of other CUG-dependent mRNAs was not affected by the CUG-to-AUG mutation at *RNF187* (**Extended Data Fig. 6b**). We conclude that a non-canonical CUG start codon confers leucine sensitivity to RNF187 translation, and constitutive degradation converts impaired synthesis into rapid loss of the suicide inhibitor. Distinct from cytosolic amino acid sensors that act through ligand binding, this circuit therefore senses leucine availability by modulating protein dynamics.

### CUL2^FEM1B^-dependent ETC activation during amino acid stress

Immunofluorescence microscopy showed that RNF187/TRIM44 localizes to mitochondria, dependent on the ability of CUL2^FEM1B^ to engage its mitochondrial anchor TOM20 (**Extended Data Fig. 7a-d**). Together with the known role of CUL2^FEM1B^ in regulating the electron transport chain (ETC) ^37–40^, these findings implied that RNF187/TRIM44 may communicate leucine availability to mitochondria, allowing cells to preserve respiratory capacity during metabolic stress ^31,63,64^. To test this hypothesis, we first asked whether RNF187/TRIM44 controls the established roles of CUL2^FEM1B^ in mitochondrial protein import and ETC activation ^37,38^. Indeed, *RNF187*/*TRIM44* deletion improved mitochondrial import and oxidative metabolism, as expected for CUL2^FEM1B^ activation, whereas cells expressing endogenous ubiquitylation-resistant *RNF187^4KR^* showed reduced protein import and lower ETC activity (**Fig. 5a; Extended Data Fig. 7e**).

**Figure 5:**
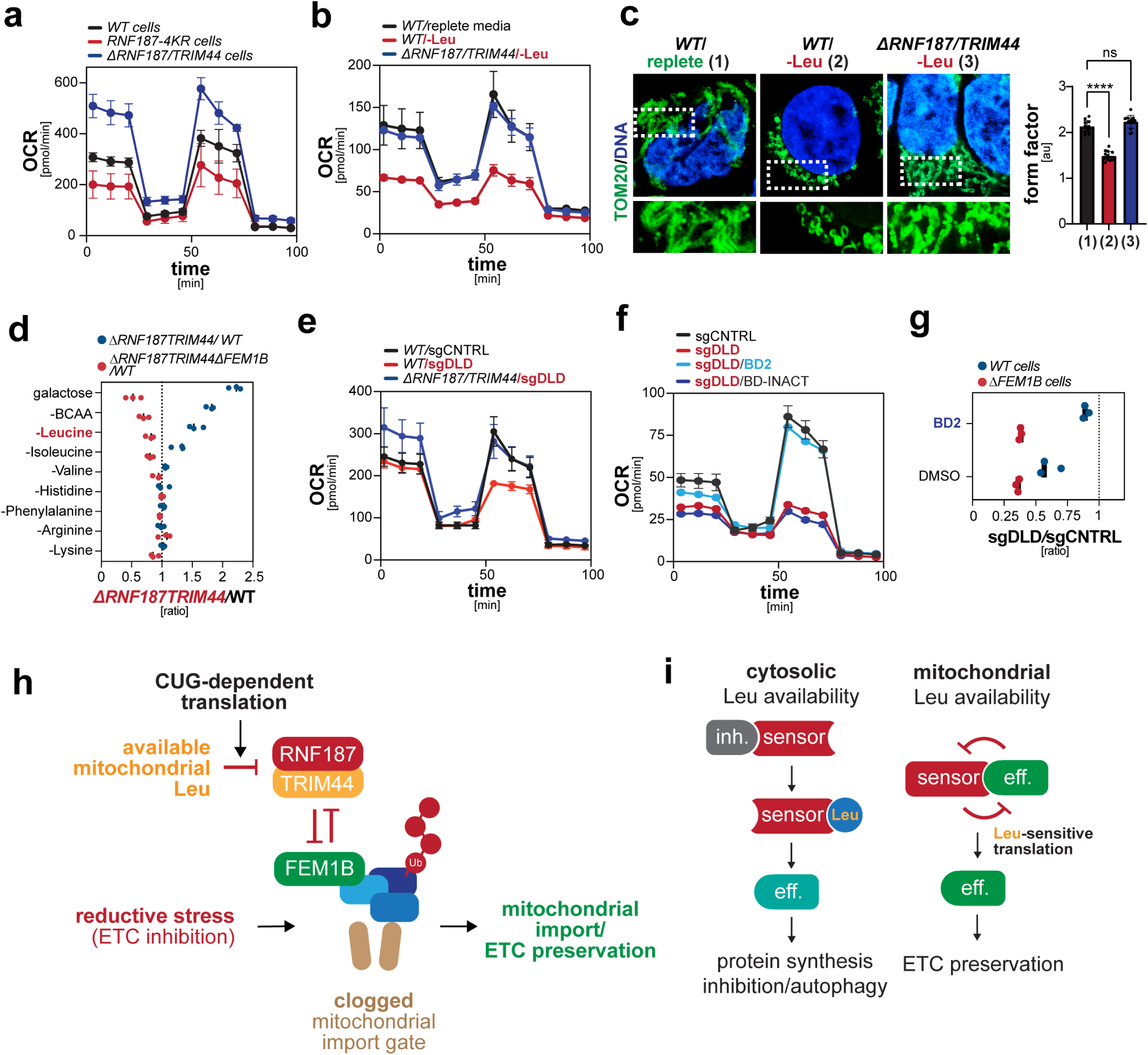
RNF187/TRIM44 depletion protects the electron transport chain from leucine stress. **a.** RNF187/TRIM44 gate ETC activity in 293T cells. The oxygen consumption rate of *WT*, *ΔRNF187/ΔTRIM44*, or *RNF187-4KR* cells was measured by the Agilent Seahorse Mito Stress Test. **b.** Loss of RNF187/TRIM44 preserves ETC activity under leucine stress. *WT* cells grown in replete or Leu-free (-Leu) media, or *ΔRNF187/ΔTRIM44* cells grown in Leu-free media and the oxygen consumption rate was measured via the Agilent Seahorse Mito Stress Test. **c.** Loss of RNF187/TRIM44 preserves mitochondrial morphology despite leucine stress. *WT* or *ΔRNF187/ΔTRIM44* cells were grown in replete or Leu-free media for 4h and were stained for TOM20 (mitochondrial marker; green) and Hoechst (DNA marker; blue) and imaged by immunofluorescence confocal microscopy. Quantification of the mitochondrial form factor as an indication of organellar fragmentation is shown on the right. **d.** Loss of RNF187/TRIM44 protects cell fitness during leucine depletion dependent on *FEM1B*. Cell competition assays of *WT* with either *ΔRNF187/ΔTRIM44* or *ΔRNF187/ΔTRIM44/ΔFEM1B* cells under the indicated conditions. Datapoints represent n=3 biological replicates. **e.** Loss of RNF187/TRIM44 preserves ETC activity in cells depleted of the mitochondrial leucine-catabolizing enzyme DLD. Cells were analyzed via the Seahorse Mito Stress Test, as described above. **f.** Agonist-dependent CUL2^FEM1B^ activation phenocopies the effects of RNF187/TRIM44-depletion. *WT* cells were transduced with an sgRNA targeting DLD or a control sgRNA, and cells were then incubated with the CUL2^FEM1B^ agonist BD2 or an inactive control compound (BD-INACT). Oxygen consumption was measured by the Seahorse Mito Stress Test. **g.** CUL2^FEM1B^ activation through BD2 restores fitness of *DLD*-deficient cells, as determined by cell competition fitness assays. Datapoints represent n=3 biological replicates. **h.** Model of sensing mitochondrially available leucine through RNF187/TRIM44. Cells with sufficient leucine available for mitochondrial use produce RNF187 through CUG-dependent translation to reserve a pool of inhibited CUL2^FEM1B^. CUL2^FEM1B^ constantly degrades RNF187, and subsequently TRIM44, to cycle between active and inhibited states, thus creating a dynamic system for regulation. Leucine depletion impairs RNF187 synthesis, thereby leading to RNF187/TRIM44 depletion and CUL2^FEM1B^ activation that preserves mitochondrial activity. **i.** Comparison of nutrient sensing mechanisms that detect cytosolic and mitochondrial Leu availability, respectively.

Having seen that RNF187/TRIM44 gates CUL2^FEM1B^’s canonical functions, we tested whether this circuit modulates mitochondrial activity in response to amino acid scarcity. We depleted cells of leucine, which caused the expected inhibition of oxidative phosphorylation (**Fig. 5b**) ^65^. Strikingly, deletion of *RNF187*/*TRIM44* restored ETC activity (**Fig. 5b**), suggesting that complete loss of RNF187/TRIM44 can activate CUL2^FEM1B^ to an extent that safeguards mitochondrial output even under sustained amino acid depletion. *RNF187/TRIM44* deletion also protected leucine-deprived cells from mitochondrial fragmentation (**Fig. 5c**), and it restored cell fitness during prolonged leucine stress (**Fig. 5d**). The protective effects of *RNF187*/*TRIM44* deletion required CUL2^FEM1B^, as *ΔRNF187/ΔTRIM44/ΔFEM1B* cells showed comparable sensitivity to leucine deprivation as cells lacking *FEM1B* alone (**Fig. 5d**). We made similar observations when leucine metabolism was dysregulated by deletion of the disease gene *DLD*: while *DLD* inactivation inhibited oxidative metabolism (**Fig. 5e**), as expected ^66^, deletion of *RNF187*/*TRIM44* restored mitochondrial function and cell fitness in this genetic background (**Fig. 5e; Extended Data Fig. 7f**). The decrease in RNF187/TRIM44 therefore unleashes CUL2^FEM1B^ to sustain mitochondrial function, strongly suggesting that RNF187/TRIM44 communicates leucine levels to mitochondria to ensure organellar activity during metabolic fluctuations.

We finally wanted to test whether RNF187/TRIM44 acts specifically via CUL2^FEM1B^, which would reveal that this sensor selectively relays amino acid levels to mitochondria. If RNF187/TRIM44 predominantly functions through CUL2^FEM1B^, then activating this E3 ligase by orthogonal means should be sufficient to preserve mitochondrial function during leucine stress. To address this question, we turned to a recently developed small molecule E3 ligase agonist, BD2, that stimulates CUL2^FEM1B^ activity independently of RNF187/TRIM44 ^37^. Importantly, BD2 restored ETC function and cell fitness in the absence of *DLD*, dependent on the expression of *FEM1B* (**Fig. 5f, g**). We conclude that cells sense leucine availability through RNF187/TRIM44 and specifically communicate this information via CUL2^FEM1B^ to the mitochondrial ETC. Cells therefore rely on independent sensors to relate leucine levels to either cytoplasmic or mitochondrial effectors, revealing a compartmentalized logic of nutrient sensing that reflects the basic architecture of eukaryotic cells.

## Discussion

Our discovery of RNF187/TRIM44 as a leucine-sensitive CUL2^FEM1B^ inhibitor revealed that cells independently communicate amino acids levels to cytoplasmic and mitochondrial effectors, which in turn can respond in a manner tailored to the biosynthetic requirements of each compartment (**Fig. 5h, i**). While cytoplasmic sensors directly bind leucine and undergo conformational changes that alter effector interactions, the mitochondrial sensor RNF187/TRIM44 functions through modulation of protein dynamics. Central to this regulation is the leucine-sensitive translation of RNF187 mRNA combined with constitutive degradation of the RNF187 protein. When leucine levels drop, RNF187 translation is reduced, RNF187 protein is depleted, and CUL2^FEM1B^ is activated to promote mitochondrial protein import and ETC assembly. Leucine stress therefore retools CUL2^FEM1B^ from being inhibited by RNF187/TRIM44 to targeting its substrates, a ubiquitin switch that preserves mitochondrial integrity despite fluctuations in the abundance of this metabolite.

Critical to this regulation is the dependence of RNF187 translation on a CUG start codon. CUG typically supports translation initiation less efficiently than AUG ^60,61,67,68^, and the well-characterized examples MYC, FGF2 or PTEN use CUG to generate alternative isoforms alongside dominant AUG-initiated proteins ^69–71^. In contrast to these cases, RNF187 is exclusively dependent on CUG, which places production of this mitochondrial regulator under strict leucine-sensitive translational control. The capacity of CUG-dependent translation to sustain sufficient levels of the highly unstable RNF187 is striking and may reflect the strong Kozak sequence of RNF187 together with other factors, such as potential RNA structures close to the translation initiation site. Given its importance for ensuring mitochondrial integrity, understanding how CUG-dependent translation of RNF187 can be so efficient will be an important avenue for future work.

CUG start codons can support translation initiation through near-cognate recognition by the canonical initiator Met-tRNA_i_^Met^ ^60^. However, CUG start codons are also read out by Leu-tRNA^Leu^ ^62^, and the amino acid sensitivity of RNF187 translation suggests that reduced charging of this tRNA is responsible for the decreased RNF187 synthesis as leucine availability falls. Even if Leu-tRNA^Leu^ is only partially used to initiate RNF187 synthesis, the rapid degradation of RNF187 through CUL2^FEM1B^ amplifies changes in translation efficiency into larger differences in RNF187 abundance. Indeed, RNF187 is among the most unstable proteins in human cells, and its CUL2^FEM1B^-dependent degradation is essential for leucine sensing. CUG-dependent translation of RNF187 mRNA therefore cooperates with constitutive degradation of the RNF187 protein to convert a drop in leucine supplies into large changes in the abundance of this CUL2^FEM1B^ inhibitor.

Our work shows that the RNF187/TRIM44 sensor specifically acts through CUL2^FEM1B^. However, the ability of CUL2^FEM1B^ to buffer amino acid fluctuations is temporarily limited: as CUL2^FEM1B^ acts by increasing import and assembly of new ETC complexes ^37–40^, it depends on cytoplasmic synthesis of ETC subunits that will eventually cease during amino acid stress ^23^. Cells also seem to restrict the extent of CUL2^FEM1B^ stimulation by leucine depletion, potentially to avert the release of toxic reactive oxygen species upon hyperactivation of the ETC. RNF187 is not fully depleted upon leucine stress (**Fig. 4e**), and the ETC is eventually inhibited (**Fig. 5b**), but more complete elimination through *RNF187*/*TRIM44* deletion or additional small molecule-dependent CUL2^FEM1B^ activation restored ETC function even upon prolonged dysregulation of leucine metabolism. These findings imply that leucine sensing through RNF187/TRIM44 has been optimized to meet the metabolic functions of mitochondria without causing oxidative stress. Amino acid sensing therefore follows a compartmentalized logic that reflects the metabolic division-of-labor within eukaryotic cells, allowing distinct locations to react to changes in nutrient supplies as best suited to their unique biosynthetic requirements.

## Acknowledgements

We thank all of the members of our laboratories for enthusiastic support and many suggestions for this work; J. Zuber (IMP Vienna) for sharing the human whole genome sgRNA library; QB3 Genomics, UC Berkeley, Berkeley, CA, for Illumina sequencing; D. Toso and the members of the Cal-Cryo cryo-EM facility at QB3-Berkeley for assistance on cryo-EM data collection; the UCB Cell Culture Facility which is supported by The University of California Berkeley (RRID is SCR_017924); and M. Ghassemian and the members of the UCSD Biomolecular and Proteomics Mass Spectrometry facility for assistance in running proteomics MS samples.

## Funding

R.S. was supported by a predoctoral fellowship from the American Heart Association (24PRE119575). M.H. was funded by the Deutsche Forschungsgemeinschaft (DFG, German Research Foundation; HE 9330/1-1). N.K. was supported by a Research Fellowship for Young Scientists from the Japan Society for the Promotion of Science (25KJ0214). This work was supported by the Howard Hughes Medical Institute (M.R), an NIGMS RO1 to M.R. (GM151335-01), and an NIGMS R35 to G.A.B (R35GM134886). M.R. is an Investigator of the Howard Hughes Medical Institute.

## Contributions

R.S. conceived of, performed and analyzed experiments including affinity-purifications, stability measurements, proteomics, leucine sensing, cryo-EM analysis, cell culture experiments, and *in vitro* reconstitutions. S.C. performed mitochondrial functional analyses. C.H., R.M., and B.T. performed cellular and biochemical experiments. N.K., R.S., and G.A.B. performed and interpreted ribosome profiling experiments. M.H. performed CRISPR screening. L.P. and C.R. performed global ubiquitylation site analyses. Z.Y. collected and processed cryo-EM data. M.R. and G.A.B. helped to plan and interpret experiments. R.S. and M.R. wrote the manuscript with input from all authors.

## Competing interests

M.R. is a co-founder and scientific advisory board member of Nurix Therapeutics; co-founder, consultant and scientific advisory board member of Lyterian Therapeutics; co-founder and consultant of Zenith Therapeutics; co-founder of Reina Therapeutics; and iPartner at The Column Group. L.P. and C.R. are employees of Genentech. The other authors declare no competing interests.

---

**Extended Data Figure 1:**
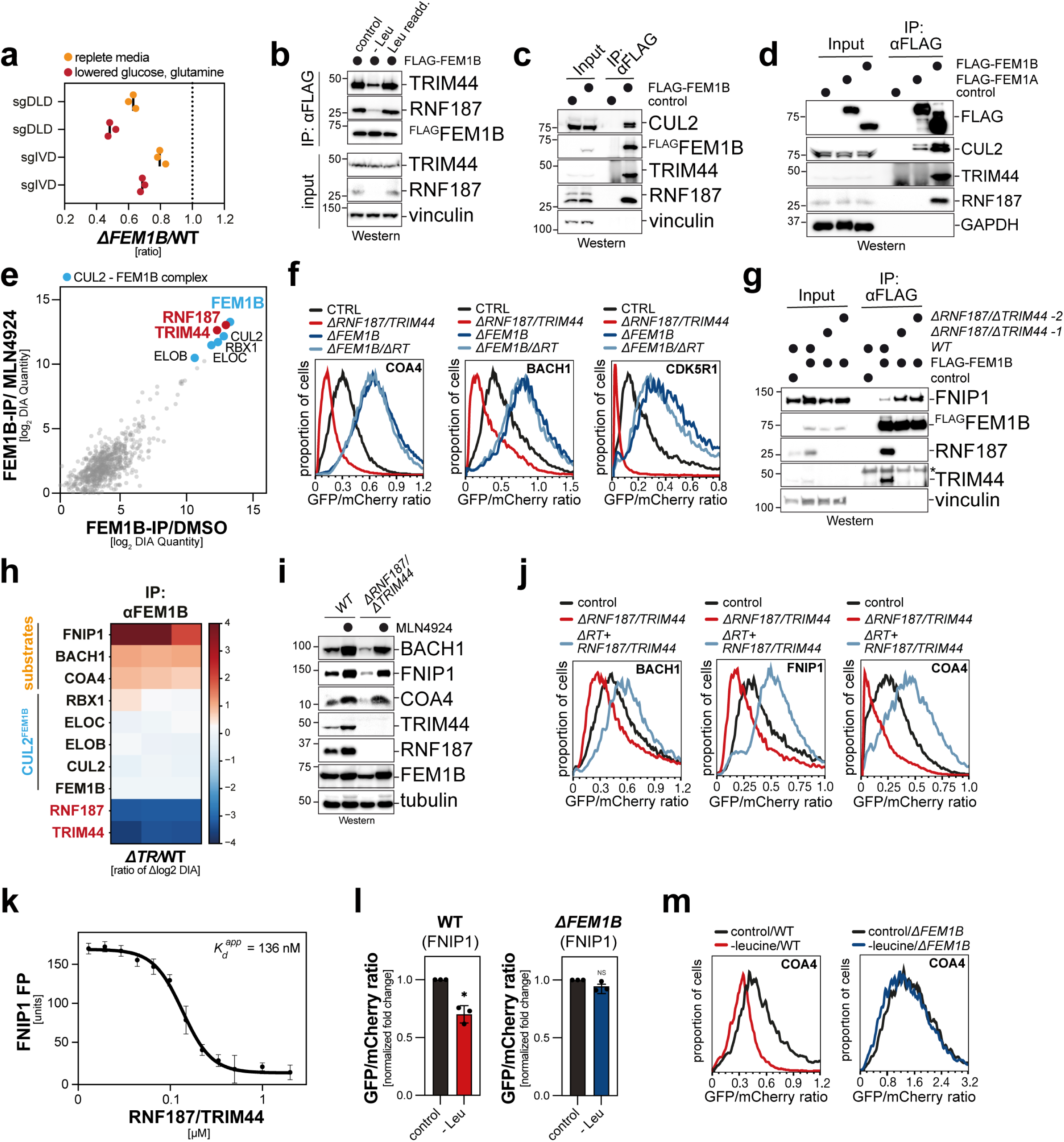
RNF187/TRIM44 is a leucine-sensitive inhibitor of CUL2^FEM1B^. **a.** Validation of synthetic lethality screen hits DLD and IVD. GFP-labeled *WT* and mCherry-labeled *ΔFEM1B* cells were mixed at equal numbers, depleted of either DLD or IVD via sgRNAs, and incubated for 12d. As indicated, low glucose and glutamine media was used to increase reliance on mitochondrial function. The ratio of *WT* to *ΔFEM1B* cells was determined by flow cytometry. Datapoints represent n=3 biological replicates. **b.** Validation of proteomic analyses by FEM1B immunoprecipitation coupled to Western blotting. Endogenous ^FLAG^FEM1B was affinity-purified from cells cultured in replete media, cells switched to leucine-free media, and cells initially switched to leucine-free media then changed to leucine-free media supplemented by L-leucine. Bound proteins were determined by Western blotting. Similar results in *n*=2 independent experiments. **c.** Validation of endogenous RNF187 and TRIM44 binding to CUL2^FEM1B^, as determined by ^FLAG^FEM1B immunoprecipitation coupled to Western blotting. Similar results in *n*=4 independent experiments. **d.** RNF187 and TRIM44 bind FEM1B, but not the closely related FEM1A, as determined by FLAG-FEM1A/FEM1B immunoprecipitation coupled to Western blotting. Similar results in *n*=2 independent experiments. **e.** RNF187 and TRIM44 are abundant interactors of CUL2^FEM1B^. Endogenous ^FLAG^FEM1B was immunoprecipitated from cells treated with either DMSO or MLN4924, and interactors were determined by mass spectrometry. **f.** Deletion of *RNF187* and *TRIM44* strongly destabilizes CUL2^FEM1B^ substrate reporters, including COA4 (regulator of protein import), BACH1 (molecular glue dependent heme stress response regulator), and CDK5R1 (potential C-end rule substrate). *ΔRT: ΔRNF187/ΔTRIM44.* Similar results in *n*=3 independent experiments. **g.** RNF187 and TRIM44 prevent CUL2^FEM1B^ substrate binding in cells. ^FLAG^FEM1B was immunoprecipitated from either *WT* cells or from two independent *ΔRNF187/ΔTRIM44* clones, and binding of the CUL2^FEM1B^-substrate FNIP1 was detected by Western blotting. **h.** RNF187 and TRIM44 prevent CUL2^FEM1B^ substrate binding. Endogenous ^FLAG^FEM1B was immunoprecipitated from either *WT* or *ΔRNF187/ΔTRIM44* cells, and binding of the CUL2^FEM1B^-substrates FNIP1, BACH1, and COA4 was detected by mass spectrometry. Data of n=3 technical MS-replicates shown for each condition. **i.** RNF187/TRIM44 protect CUL2^FEM1B^ substrate levels. The abundance of endogenous CUL2^FEM1B^ substrates (BACH1, FNIP1, COA4) was determined in either *WT* or *ΔRNF187/ΔTRIM44* cells using Western blotting. As indicated, cells were treated with the NEDD8-E1 inhibitor MLN4924, which is known to prevent CUL2^FEM1B^ substrate turnover. Similar results in *n*=2 independent experiments. **j.** Overexpression of RNF187/TRIM44 stabilizes CUL2^FEM1B^ substrates. Stability reporters of the CUL2^FEM1B^ substrates FNIP1, COA4, and BACH1 were exogenously expressed in *WT*, *ΔRNF187/ΔTRIM44*, or *ΔRNF187/ΔTRIM44* (*ΔRT*) cells that overexpressed exogenous RNF187 and TRIM44 and reporter stability was analyzed by flow cytometry. Similar results in *n*=3 independent experiments. **k.** RNF187/TRIM44 prevent substrate recognition by FEM1B *in vitro*. Recombinant RNF187/TRIM44 were titrated into complexes between FEM1B and a TAMRA-labeled FNIP1 degron peptide, and degron binding was monitored by fluorescence polarization. Data are mean +/- SD from *n*=3 independent experiments. **l.** Leucine depletion stimulates CUL2^FEM1B^ substrate degradation in cells. Stability of a FNIP1 CUL2^FEM1B^ substrate reporter was analyzed in either *WT* or *ΔFEM1B* cells using flow cytometry. As indicated, cells were incubated in media depleted of leucine immediately prior to analysis. Quantification of median fluorescence intensity ratios (MFI) from *n*=3 independent experiments is shown; a representative flow chart is shown in Fig. 1k. **m.** CUL2^FEM1B^-dependent substrate degradation improves during leucine stress. Stability of a COA4 CUL2^FEM1B^ substrate reporter was analyzed in either *WT* or *ΔFEM1B* cells using flow cytometry. As indicated, cells were incubated in media depleted of leucine immediately prior to analysis. Similar results in *n*=2 independent experiments.

**Extended Data Figure 2:**
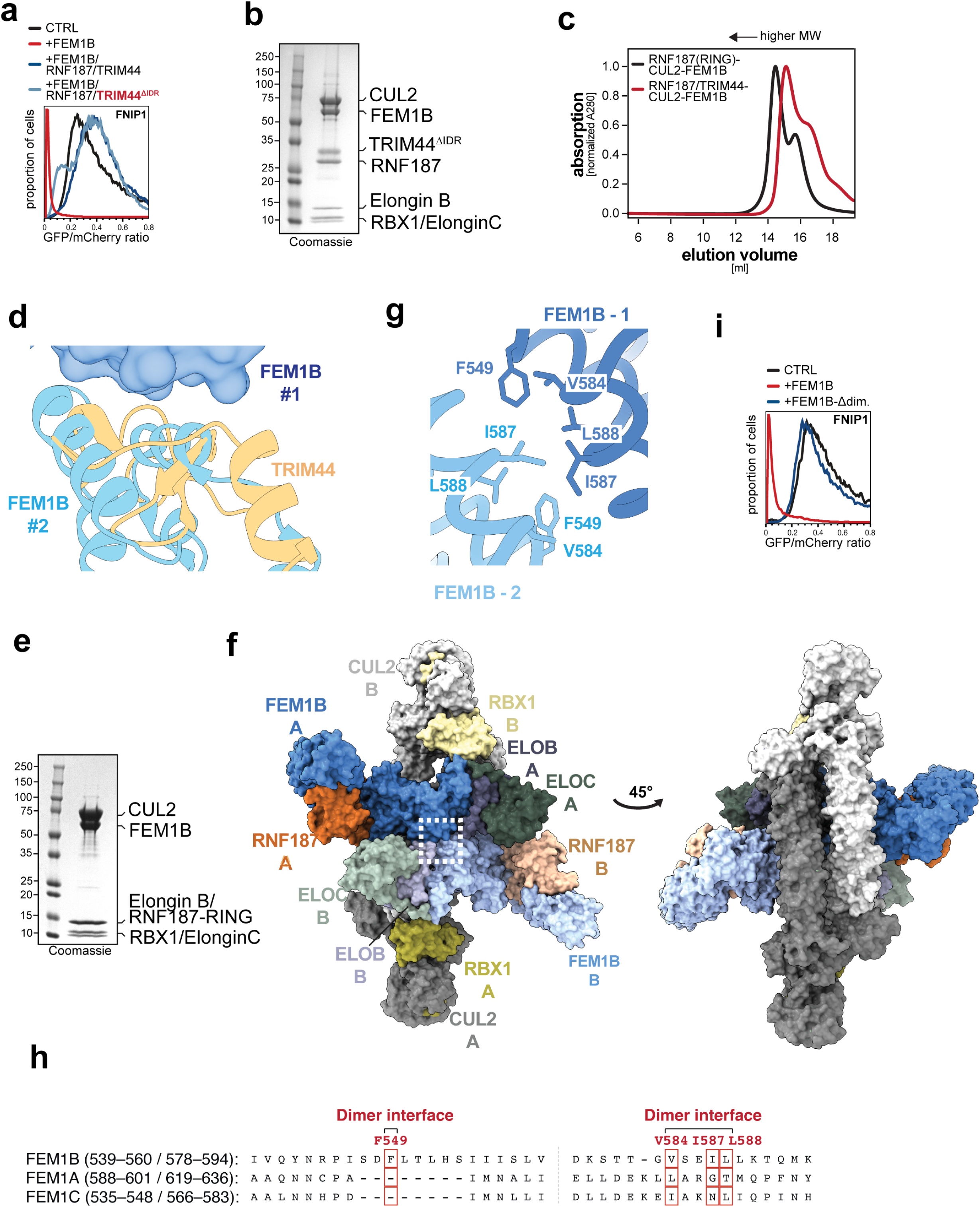
Biochemical analysis of CUL2^FEM1B^ inhibition through RNF187/TRIM44. **a.** Swapping a charged disordered region in TRIM44 for a shorter G/S-linker does not affect CUL2^FEM1B^-substrate degradation in cells. Degradation of a FNIP1 substrate reporter was induced by co-expression of FEM1B. As indicated, either RNF187/TRIM44 or RNF187/TRIM44^ΔIDR^ were co-expressed with FEM1B. Substrate stability was determined by flow cytometry. Similar results in *n*=2 independent experiments. **b.** Analysis of a recombinant complex containing CUL2, FEM1B, Elongin B, Elongin C, RBX1, RNF187, TRIM44^ΔIDR^, and the cytosolic domain of TOM20 [62-117] by gel electrophoresis and Coomassie staining. TOM20 [6 kDa] had to be run off the gel to visualize the presence of both RBX1 and Elongin C. **c.** Size exclusion chromatography elution of TRIM44-free and TRIM44-bound complexes shows the dimer-to-monomer transition of the CUL2^FEM1B^-RNF187-TOM20 complex dependent on TRIM44. **d.** TRIM44 binds the same surface of FEM1B that is crucial for mediating CUL2^FEM1B^ dimerization. TRIM44 therefore clashes with the dimerizing FEM1B protomer. **e.** Analysis of a recombinant complex containing CUL2, FEM1B, Elongin B, Elongin C, RBX1, RNF187-RING [1-135], and the cytosolic domain of TOM20 by gel electrophoresis and Coomassie staining. TOM20 had to be run off the gel to visualize RBX1 and Elongin C. **f.** Cryo-EM structure of the CUL2-ElonginB-ElonginC-RBX1-FEM1B-RNF187(RING)-TOM20 complex at an overall resolution of 3.3Å. The key dimerization interface between FEM1B molecules is highlighted in the white box. **g.** Zoom into the dimerization interface between two FEM1B molecules in the TRIM44-free dimeric CUL2^FEM1B^-RNF187(RING) complex. **h.** The FEM1B dimerization interface is not conserved with its close homologs FEM1A and FEM1C. **i.** FEM1B dimerization is required for substrate degradation. A FNIP1 stability reporter was analyzed by flow cytometry in cells that either overexpressed wt-FEM1B or a FEM1B variant with the four critical dimerization residues mutated to Ala. Similar results in *n*=3 independent experiments.

**Extended Data Figure 3:**
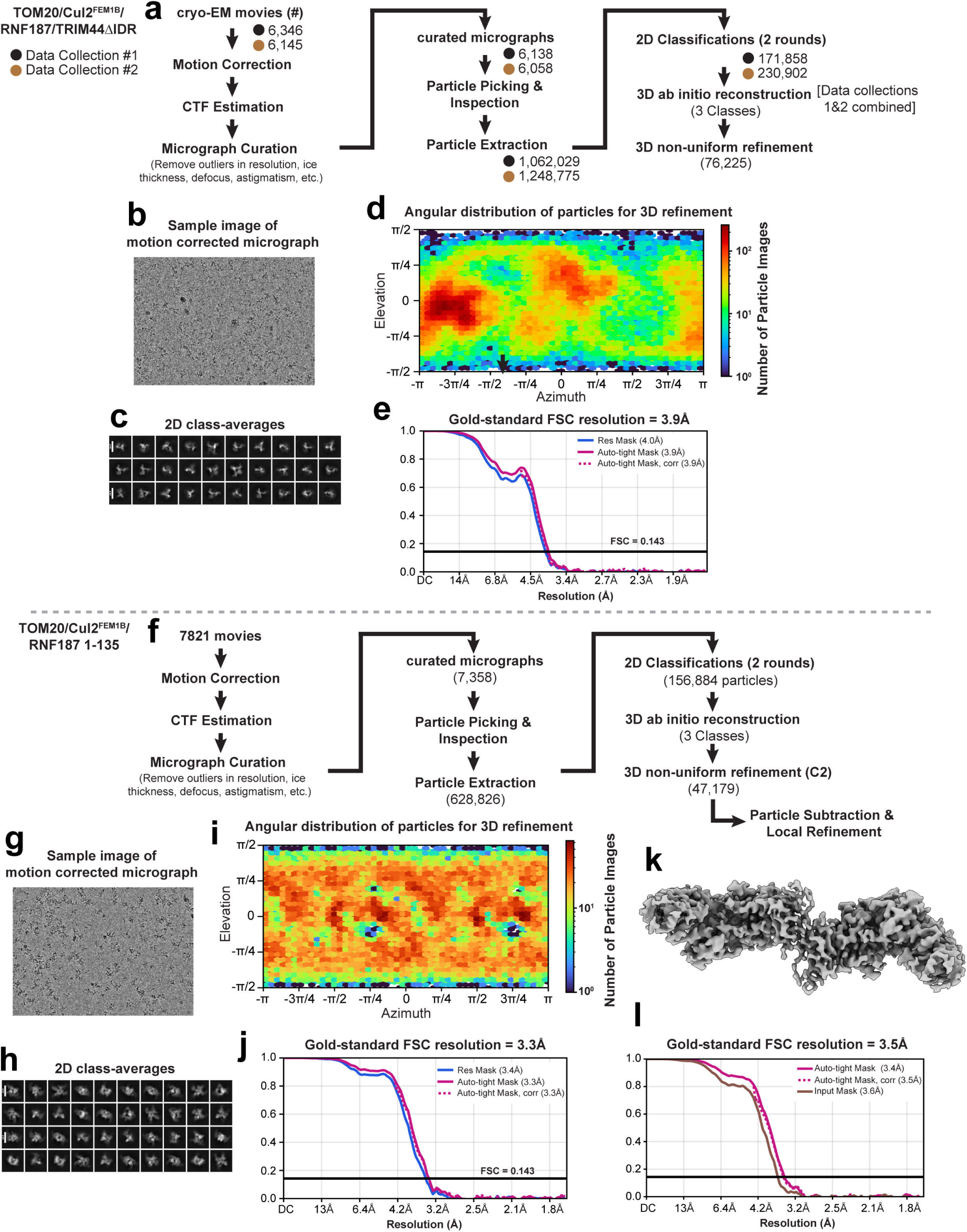
Cryo-EM processing workflows. **a.** Cryo-EM data processing workflow of the TOM20-CUL2^FEM1B^-RNF187-TRIM44^ΔIDR^ complex in monomeric conformation. **b.** Motion-corrected and denoised micrograph of the monomeric complex. **c**. Representative 2D class averages for the monomeric complex. **d.** Angular distribution of particles for the monomeric complex. **e.** FSC curves from refinements for the monomeric complex. **f.** Cryo-EM data processing workflow of the TOM20-CUL2^FEM1B^-RNF187 1-135 complex in dimeric conformation. **g.** Motion-corrected and denoised micrograph of the dimeric complex. **h**. Representative 2D class averages for the dimeric complex. **i.** Angular distribution of particles for the dimeric complex. **j.** FSC curves from refinements for the dimeric complex. **k, l.** Local refinement and FCS curve of the FEM1B-RNF187 interface region.

**Extended Data Figure 4:**
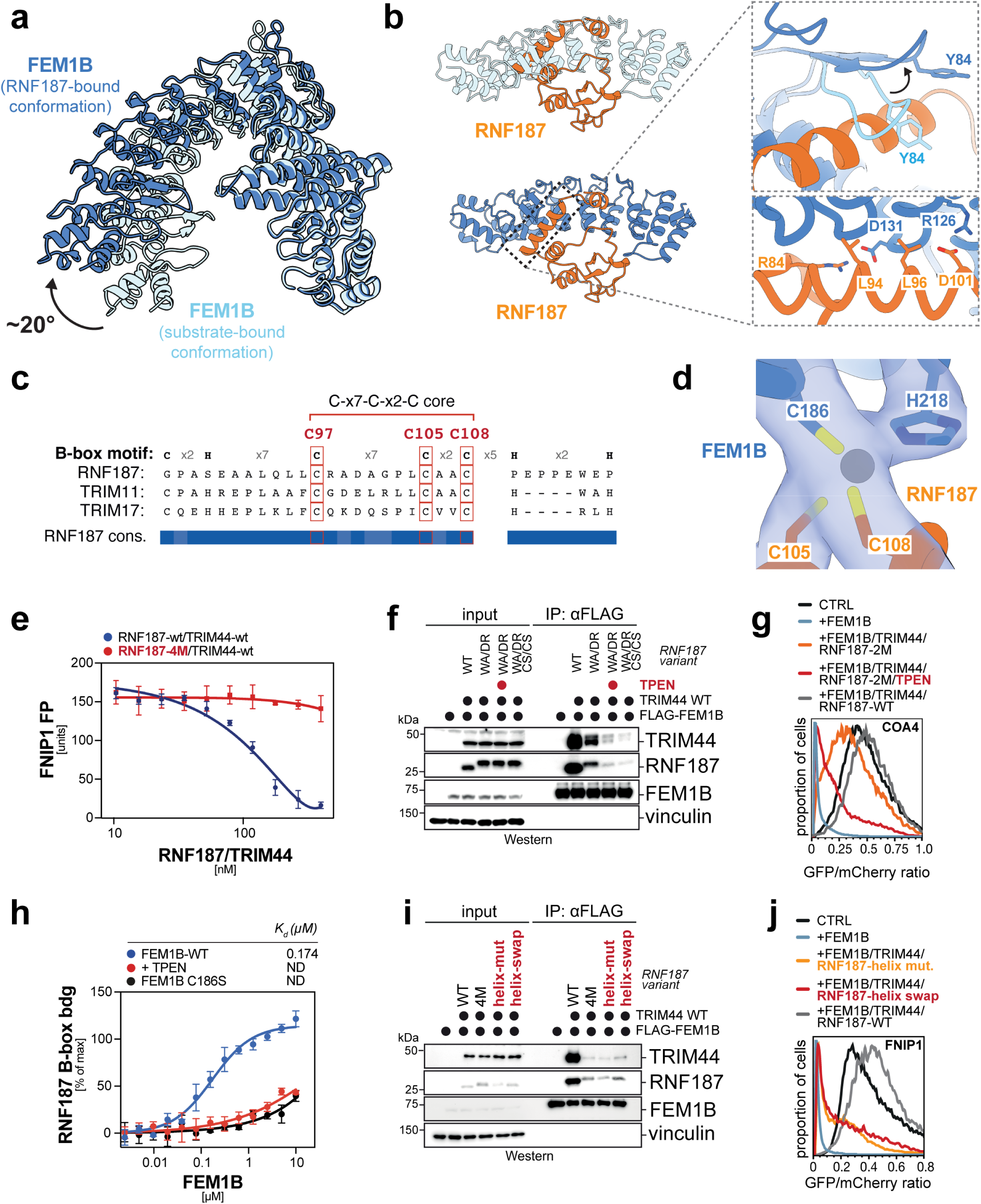
Validation of CUL2^FEM1B^-structures bound to RNF187/TRIM44. **a.** RNF187 binding to FEM1B results in an outward movement of the amino-terminal ankyrin repeats of FEM1B compared to substrate-bound structures. RNF187-bound FEM1B is shown in dark blue; substrate-bound FEM1B is shown in light blue. **b.** A B-box rearrangement results in a long α-helix that binds under a FEM1B lid centered on FEM1B-Y84. The end of this α-helix docks against FEM1B-R126, a residue required to engage pseudosubstrate inhibitors and C-end degrons. The conformation of substrate-bound FEM1B (shown in light blue above) would prevent binding of RNF187. **c.** The Cys residues in the B-box of RNF187 are conserved with B-boxes of other TRIM-family members. **d.** Zoom into Zinc-chelation site at the interface of FEM1B and RNF187. Zinc-binding residues in both proteins are highlighted; C186 and H218 in FEM1B are known to be required for recognition of reductive stress substrates ^40^. **e.** RNF187 prevents FEM1B-degron recognition dependent on residues required for FEM1B-binding, as shown for a TAMRA-labeled FNIP1 degron peptide. Degron binding was monitored by fluorescence polarization. Data are mean +/- SD from *n*=3 independent experiments. **f.** Zinc-chelation by TPEN or mutation of Zinc-binding C186 in FEM1B impedes recognition of the RNF187/TRIM44 complex. ^FLAG^FEM1B was co-expressed with RNF187/TRIM44, affinity-purified, and analyzed for binding partners by Western blotting. As indicated, RNF187 variants (WA/DR: mutation of Trp-binding pocket and R126-site interacting residues; CS: mutation of C186 interacting residues) were expressed. TPEN was added as indicated. **g.** Zinc chelation is required for full RNF187/TRIM44 inhibitor activity. The stability of the CUL2^FEM1B^-substrate COA4 was analyzed by flow cytometry upon FEM1B overexpression (induced degradation) or co-expression of FEM1B with RNF187/TRIM44 (inhibition); RNF187-2M/TRIM44 (reduced inhibition; 2M: WA/DR); or RNF187-2M/TRIM44 and TPEN (further reduced inhibition). Similar results in *n*=2 experiments. **h.** Zinc-dependent binding of RNF187 to FEM1B. Binding of a TAMRA-labeled RNF187 peptide encompassing the bridging helix and the Zinc-coordinating residues [RNF187 residues 83-112 (ARDGPASEAALQLLCRADAGPLCAACRMAA)] to recombinant FEM1B was analyzed by fluorescence polarization. As indicated, FEM1B-C186S was used or TPEN was added. Data are mean +/- SD from *n*=3 independent experiments. **i.** Mutation of the RNF187 α-helix (R84D, L94A, L96A) or swapping the α-helix with a Gly/Ser-linker of similar length impedes RNF187/TRIM44 recognition by FEM1B. ^FLAG^FEM1B was co-expressed with TRIM44 and indicated RNF187 variants and analyzed for RNF187/TRIM44-binding by affinity-purification and Western blotting. **j.** The RNF187 bridging helix is required for full inhibitor activity. The stability of the CUL2^FEM1B^-substrate FNIP1 was analyzed by flow cytometry upon FEM1B overexpression (induced degradation) or co-expression of FEM1B with RNF187/TRIM44 (inhibition); RNF187-helix mut./TRIM44 (reduced inhibition; R84D, L94A, L96A); or RNF187-helix swap/TRIM44 (reduced inhibition; Gly/Ser-linker replaces bridging helix). Similar results in *n*=3 experiments.

**Extended Data Fig. 5:**
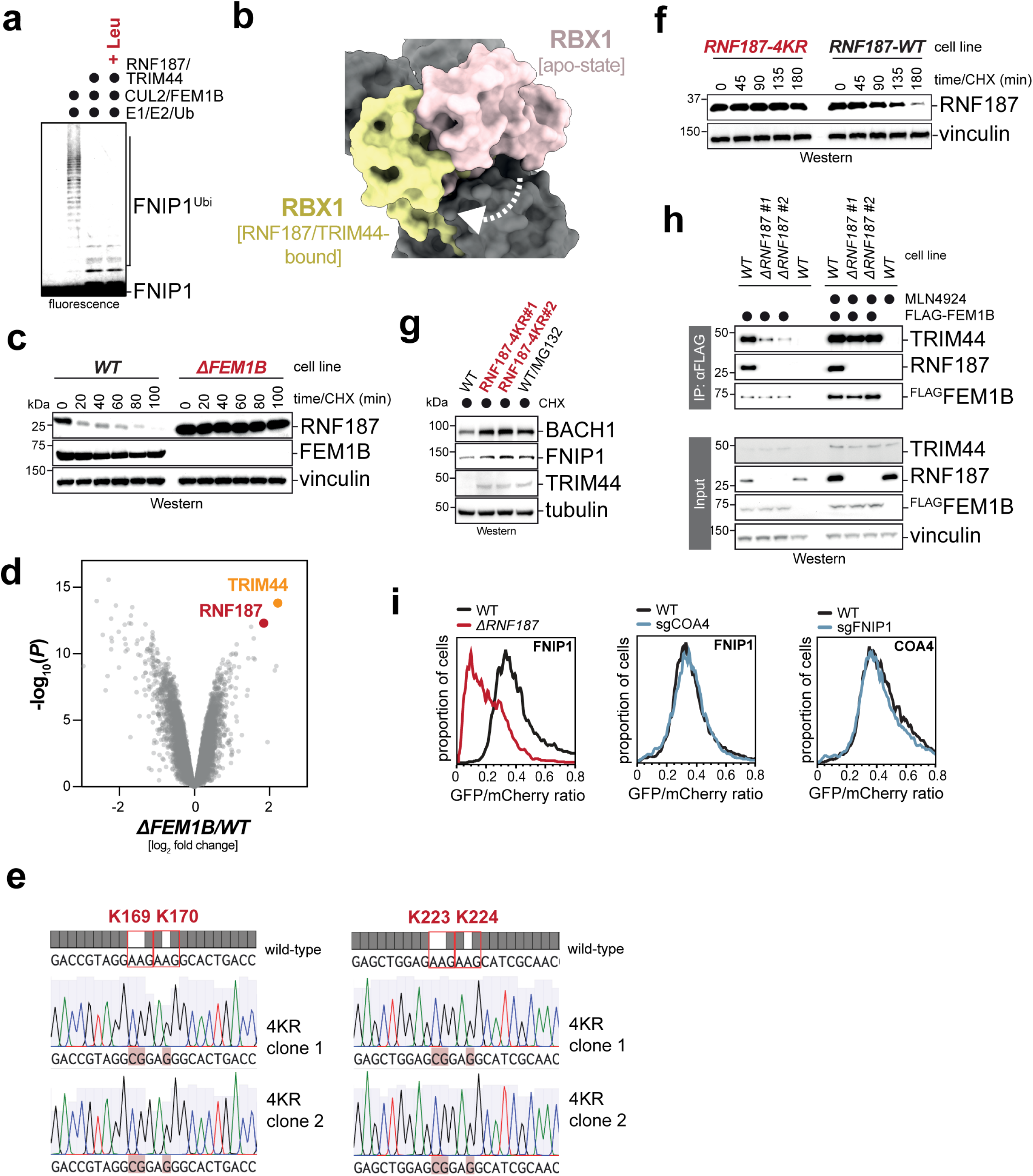
RNF187 is a suicide inhibitor of CUL2^FEM1B^. **a.** Addition of leucine does not impact CUL2^FEM1B^ regulation by RNF187/TRIM44 in a recombinant ubiquitylation system. Substrate ubiquitylation by NEDD8-modified CUL2^FEM1B^ was analyzed in the presence or absence of recombinant RNF187/TRIM44. As indicated, leucine was added. Substrate modification was detected by fluorescence imaging after gel electrophoresis. **b.** Position of RBX1 in CUL2^FEM1B^ that is either free (pink) or bound to RNF187/TRIM44 (yellow). **c.** RNF187 is degraded in a FEM1B-dependent manner. *WT* or *ΔFEM1B* cells were treated with cycloheximide, and RNF187 levels were determined by Western blotting using specific antibodies against the endogenous protein. **d.** RNF187 and TRIM44 abundance increases upon *FEM1B* deletion. Whole cell proteomic analyses of *WT* or *ΔFEM1B* cells using mass spectrometry, showing that RNF187 and TRIM44 abundance strongly increases upon CUL2^FEM1B^ inactivation. **e.** Endogenous mutation of four Lys residues, K169/K170 and K223/K224 in *RNF187*, validated by sequencing of genomic DNA for two independent clones. **f.** RNF187^4KR^ is protective against degradation. *ΔRNF187* cells lentivirally expressing RNF187 or RNF187^4KR^ (both HA tagged) were treated with cycloheximide for the indicated time points, and protein levels were determined by Western blotting. The RNF187 antibody recognition epitope overlaps with K169/K170 and K223/K224, thus a lentiviral expression approach was employed. Similar results in *n*=2 experiments. **g.** Disrupting RNF187 degradation by mutating its key ubiquitylation sites also stabilizes both TRIM44 as well as other CUL2^FEM1B^ substrates in two independent endogenous RNF187^4KR^ clones. Cells were briefly treated with cycloheximide to focus on stability, and protein levels were determined by Western blotting. As indicated, proteasome inhibitor MG132 was added as positive control. Similar results in *n*=2 experiments. **h.** *RNF187* deletion results in CUL-dependent release of TRIM44 from CUL2^FEM1B^ complexes. ^FLAG^FEM1B was affinity-purified from either *WT* or *ΔRNF187* cells. As indicated, Cullin-RING ligase activity was inhibited by MLN4924. Proteins bound to FEM1B were detected via Western blotting. **i.** While depletion of *RNF187* destabilizes CUL2^FEM1B^ substrates, depletion of canonical substrates does not have this effect, as shown with stability reporters investigated by flow cytometry as described above. Similar results in *n*=2 experiments.

**Extended Data Fig. 6:**
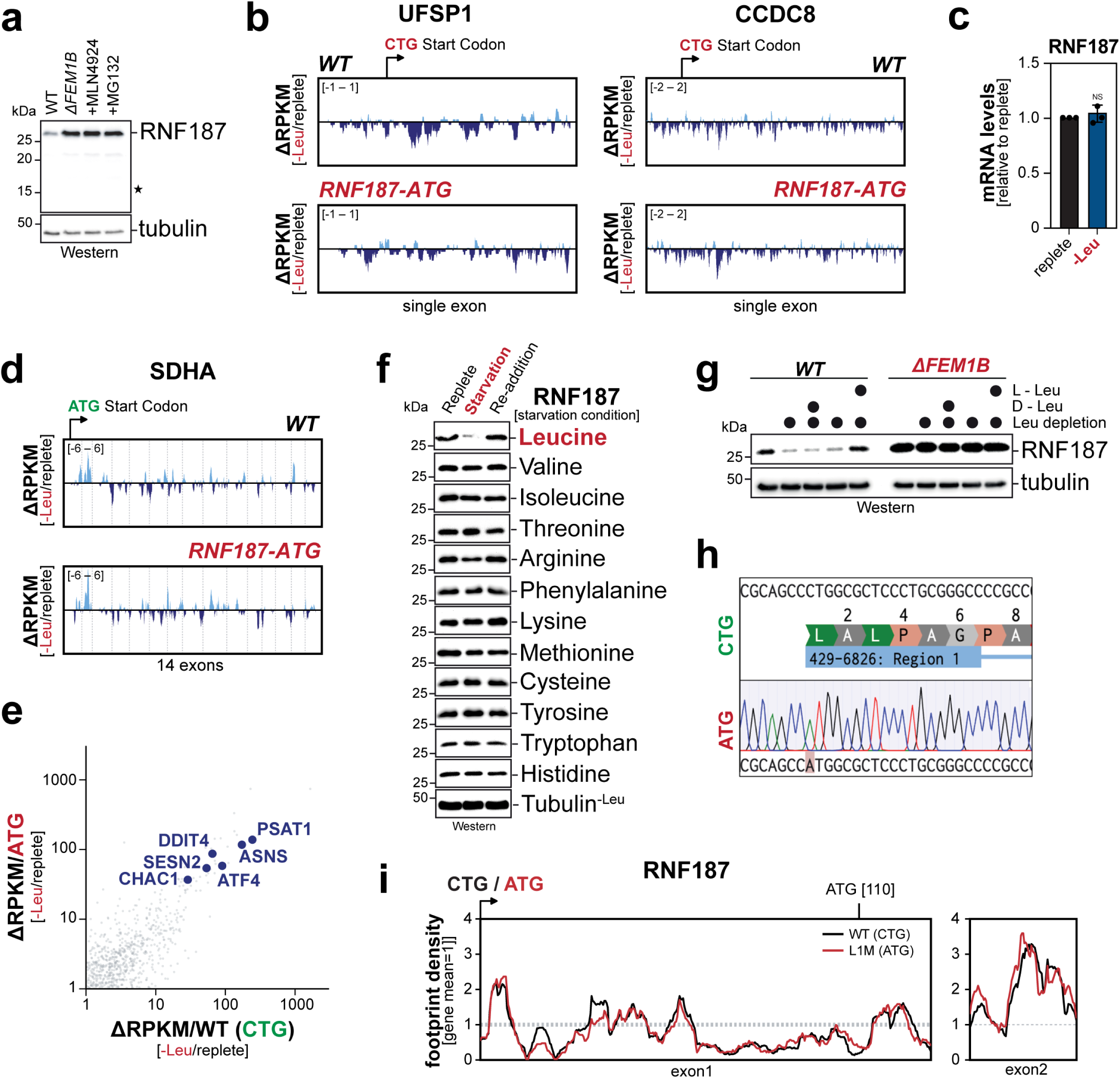
RNF187 abundance is controlled by a leucine-sensitive CUG start codon. **a.** RNF187 is not produced from the first in-frame AUG. AUG-dependent initiation would produce a truncated protein at ∼15kDa (indicated by asterisk) that could not be detected even if cells were treated with proteasome inhibitors. **b.** The CUG-start codon genes UFSP1 and CCDC8 show reduced translation initiation in response to acute leucine starvation, as shown by differential ribosome profiling in cells cultured in control media or switched to leucine-free media for 3h. Mutation of the *RNF187* start codon (CTG to ATG) does not affect their translation in the absence of leucine. **c.** RNF187 mRNA levels do not change upon leucine starvation for 3h, as determined by qPCR. Datapoints represent n=3 biological replicates. **d.** Translation of AUG-dependent mRNAs encoding housekeeping genes does not significantly change when cells were switched to leucine-free media for 3h, as determined by ribosome profiling. Similar responses were seen in *WT* and *RNF187-ATG* cells. **e.** Switching cells to leucine-free media for 3h induces the mRNA translation of genes under control of the integrated stress response, including ATF4, as determined by ribosome profiling. **f.** RNF187 levels are reduced by switching *WT* cells to leucine-free media and restored upon re-addition of L-leucine. Depletion of no other amino acid has similar effects. Except for the last lane (tubulin loading control), all Western blots show endogenous RNF187 in each of the three media conditions (full media; depletion of a single amino acid; re-addition of the respective amino acid). All starvations were conducted for 6h. Similar results in *n*=2 experiments. **g.** RNF187 levels are reduced by switching *WT* cells to leucine-free media and restored upon re-addition of L-leucine. D-leucine, which is not efficiently incorporated into proteins, does not restore RNF187 levels. *ΔFEM1B* cells do not show this regulation. Protein levels were determined by Western blotting. Similar results in *n*=2 experiments. **h.** Sequencing-dependent validation of CTG to ATG mutation in the endogenous *RNF187* loci of 293T cells. **i.** *WT* and *RNF187-ATG* cells show similar distributions of RNF187 ribosome footprints along the transcript in cells cultured in replete media, as determined by ribosome profiling. Each trace scaled to its own gene mean.

**Extended Data Figure 7:**
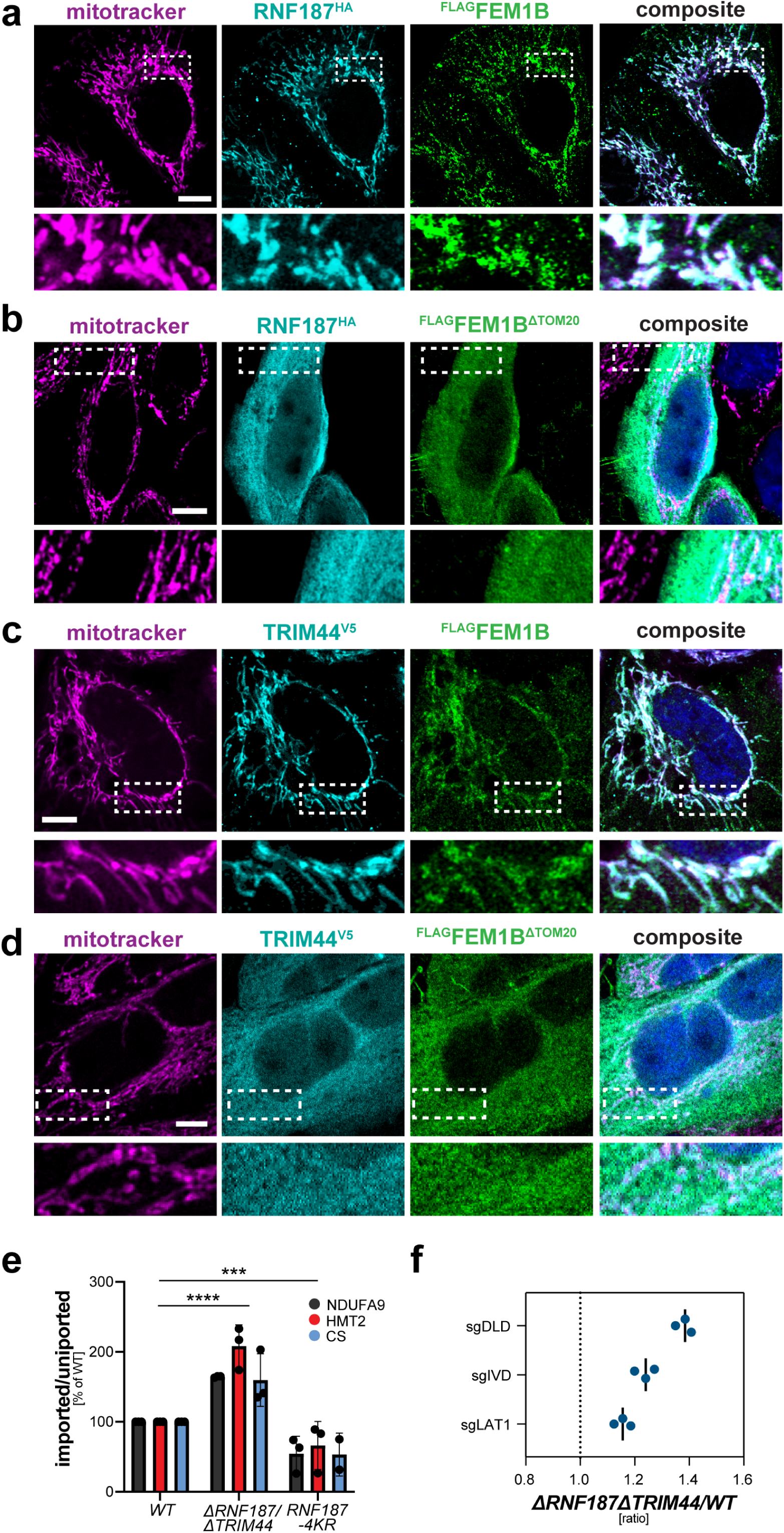
RNF187/TRIM44 gates CUL2^FEM1B^ functions in mitochondrial activation. **a.** Co-localization of co-expressed RNF187^HA^ and FEM1B^3xFLAG^ with Mitotracker, as determined by immunofluorescence microscopy. **b.** RNF187 does not localize to mitochondria if co-expressed with L18A/L25A-FEM1B^3xFLAG^, a variant unable to engage TOM20 in the outer mitochondrial membrane. **c.** TRIM44^V5^ co-localizes with mitochondria when co-expressed with FEM1B^3xFLAG^. **d.** TRIM44 does not co-localize with mitochondria when co-expressed with L18A/L25A-FEM1B^3X-FLAG^, a variant unable to engage TOM20 at the outer mitochondrial membrane. For A-D, similar results in *n*=3 experiments was observed. **e.** RNF187/TRIM44 controls CUL2^FEM1B^-dependent mitochondrial protein import. Import of three mitochondrial matrix proteins (NDUFA9, HMT2, CS) was measured in cells by GFP-complementation and flow cytometry, as described ^37,38^. Data shows quantification of three independent experiments investigating *WT*, *ΔRNF187/ΔTRIM44*, and *RNF187-4KR* cells. **f.** *ΔRNF187/ΔTRIM44* cells show a fitness benefit compared to *WT* cells when lacking enzymes of leucine metabolism, as shown by competition approaches. Datapoints represent n=3 biological replicates.

## Materials and Methods

### Mammalian Cell Culture

HEK293T and HeLa cells were maintained in DMEM + Glutamax (Gibco, 10566-016) and 10% FBS (VWR, 89510-186). All cell lines were purchased directly from the UC Berkeley Cell Culture Facility (RRID: SCR_017924), authenticated by short tandem repeat analysis and were routinely tested for mycoplasma contamination using a Mycoplasma PCR Detection kit (abmGood, G238). All cell lines tested negative for mycoplasma.

Plasmid transfections were performed using polyethylenimine (PEI; Polysciences 23966-1) at a 1:6 ratio of DNA (in μg) to PEI (in μl at a 1 mg ml^-1^ stock concentration) or Lipofectamine 3000 transfection reagent per the manufacturers’ instructions (Thermo Fisher, L3000008).

Lentiviruses were produced in low passage HEK293T cells by co-transfection of lentiviral and packaging plasmids using Lipofectamine 3000. Virus-containing supernatants were collected 48 h and 72 h after transfection, supernatants were spun down and concentrated using a Lenti-X concentrator (Takara, 631232), resuspended in complete DMEM and stored at −80 °C for later use. For lentiviral transduction, 10^5^ cells were seeded into 12-well plates and subjected to centrifugation for 45 min at 1,000*g* after addition of lentiviral particles and 6 μg ml^-1^ polybrene (Sigma-Aldrich, TR-1003). HEK293T transduced cells were selected 24 h after infection with the following concentrations when applicable: puromycin (1 μg ml^-1^; Sigma-Aldrich, P8833); blasticidin (7.5 μg ml^-1^; Thermo Fisher, A1113903).

### Preparation of Base Mediums

For growth in galactose, DMEM with no glucose (Gibco, 11966025) was supplemented with 20 mM galactose, 10% dialyzed FBS, and 4mM Glutamax. For growth in low glucose and glutamine media, DMEM with no glucose and glutamine (Gibco, A1443001) was supplemented with 1.5 g/L glucose, 10% dialyzed FBS and 1mM Glutamax.

Amino acid-free base medium, used for short-term leucine and individual amino acid starvation experiments, was prepared from DMEM without amino acids, glucose, sodium bicarbonate, and sodium pyruvate (US Biological, D9800-28). To prepare 1 L-equivalent of base medium, 7.32 g of DMEM powder, 3.7 g sodium bicarbonate, 3.5 g D-glucose, and 20 ml of 100× GlutaMAX (Gibco; 4 mM final) were dissolved in approximately 700 mL Milli-Q water. Once all components had dissolved, the pH was adjusted to 7.2, and the volume was brought to 750 mL (1.33×). The medium was filtered through a 0.22-µm filter and stored at 4 °C protected from light. For cellular competition assays, base medium was prepared in the same way but with 1.5 g D-glucose and 1mM (final) GlutaMAX per 750 ml.

### Preparation of medium without individual amino acids

Individual 100× amino acid stocks were prepared in Milli-Q water at the following concentrations (final concentrations in medium in parentheses): L-arginine (A8094, Sigma), 6.96 mg/ml, 40 mM (0.40 mM); glycine, 3.0 mg/ml, 40 mM (0.40 mM); L-histidine (H6034, Sigma), 3.1 mg/ml, 20 mM (0.20 mM); L-isoleucine, 10.5 mg/ml, 80 mM (0.80 mM); L-leucine, 10.5 mg/ml, 80 mM (0.80 mM); L-lysine monohydrochloride (L8662, Sigma), 14.6 mg/ml, 80 mM (0.80 mM); L-methionine, 3.0 mg/ml, 20 mM (0.20 mM); L-phenylalanine, 6.6 mg/ml, 40 mM (0.40 mM); L-serine, 4.2 mg/ml, 40 mM (0.40 mM); L-threonine, 9.5 mg/ml, 80 mM (0.80 mM); L-tryptophan, 1.6 mg/ml, 7.8 mM (0.078 mM); and L-valine, 9.4 mg/ml, 80 mM (0.80 mM). L-tyrosine (T8566, Sigma) was dissolved at 7.2 mg/ml (40 mM; final 0.40 mM) in 0.1 M NaOH, and L-cysteine (C7352, Sigma) at 4.84 mg/ml (40 mM; final 0.40 mM) in 0.1 M HCl. Isoleucine, leucine, phenylalanine and tryptophan were dissolved by stirring at 37 °C. All stocks were filtered through a 0.22-µm filter, aliquoted, and stored at −20 °C.

For each starvation or depletion condition, 50 mL of medium was prepared by combining 37.5 ml (0.75 equivalence, v/v) of base medium, 5 ml (0.1 equivalence) of dialyzed FBS, and 0.5 ml (0.01 equivalence) of each 100× amino acid stock (14 stocks, 7 ml total). For dropout conditions, the omitted stock(s) were replaced with an equal volume of sterile Milli-Q water. For competition assays, depletion media contained 5% of the standard DMEM concentration of the depleted amino acid(s): 25 µl of the corresponding 100× stock and 475 µl of sterile Milli-Q water were added in place of 0.5 ml of stock (e.g., 40 µM final leucine). In all cases, conditions, including the complete (+all amino acids) control, had identical composition apart from the omitted or depleted amino acid(s). Final concentrations of all amino acids added matched standard DMEM.

### Cell competition assays

HEK293T parental [WT] and edited cell lines [ΔFEM1B, ΔRNF187/TRIM44, ΔFEM1B/ΔRNF187/ΔTRIM44, RNF187^4KR^] were transduced to express either GFP or mCherry using the lentiviral pLVX-GFP-P2A-Blasticidin or pLVX-mCherry-P2A-Blasticidin vector. For sgRNA depletion competition assays, 150,000 GFP+ cells were mixed with 150,000 mCherry+ cells in 6-well plates and infected with plentiCRISPRv2-based lentiviral particles containing sgRNAs targeting the indicated genes or a non-targeting control sgRNA (sgCTRL). After 24 h, the media was exchanged for fresh media and cells were selected with puromycin for 3 days. Competition assays were conducted for 12 days after selection, with the media changed every 24 hours. The ratio is reported as (ΔEdited Line_sgRNA_/WT_sgRNA_)/(Δ*Edited line*_sgCNTRL_/WT_sgCNTRL_) for each sgRNA tested. For competition assays utilizing galactose medium or medium depleted of individual amino acids, 150,000 GFP+ cells were mixed with 150,000 mCherry+ cells in 6-well plates and allowed to adhere. 14 hours later, medium was removed, cells were washed 2X in dPBS, and replete media, galactose, or the respective amino acid depletion medium was added. Competition assays were conducted for 12 days, with the media changed every 24 hours. The percentage of mCherry^+^ cells and GFP^+^ cells was determined using a BD LSRFortessa instrument, analyzed using FlowJo 10.10.1 and normalized to the sgCTRL or replete media ratio.

For competition assays utilizing BD2, GFP^+^ cells of each genotype (WT or ΔFEM1B) were infected with sgDLD lentiviral particles and mCherry^+^ cells of each genotype (WT or ΔFEM1B) were infected with sgCTRL lentiviral particles. After 3 days of puromycin selection, cells were counted and mixed 1:1, in which 150,000 GFP^+^ wt sgDLD cells were mixed with 150,000 WT mCherry^+^ sgCTRL cells with the same done for ΔFEM1B. 50 uM BD2 or DMSO was added during plating and for the duration of treatment (7 days). The ratio of mCherry+/GFP+ cells was determined using a BD LSRFortessa instrument, analyzed using FlowJo 10.10.1 and normalized to the DMSO treated control sample.

### Protein stability reporter assay

The pCS2+-substrate-GFP-IRES-mCherry reporter constructs were generated as previously described ^72^. HEK293T cells were seeded in 6-well plates at a density of 300,000 cells. The next day, cells were transfected with reporters and any additional plasmids using PEI. After 36 hours, cells were trypsinized and resuspended in DMEM [+ 4% FBS] and strained into FACS tubes. For reporter experiments under leucine starvation, cells were initially plated into DMEM [+ 10% dialyzed FBS]. 8 hours prior to collection, cells were washed with PBS and DMEM [+ 10% dialyzed FBS, -/+ leucine] was added. For reporter experiments utilizing sgFNIP1 or sgCOA4 cells, bulk genetic depletions were first carried out using lentiCRISPRv2 (Addgene, 52961). Following selection with puromycin, cells were plated in a 6-well plate at 300,000 cells/well. For TPEN treatment, TPEN (N,N,N′,N′-Tetrakis(2-pyridylmethyl)ethylenediamine, Sigma-Aldrich, P4413) was added at 2.5uM for 16 hours. Cells were analyzed for reporter expression on a BD Bioscience LSR Fortessa. GFP/mCherry ratios were determined from the median GFP and mCherry values using FlowJo 10.10.1.

### Fluorescence polarization

Fluorescence polarization assays assessing recombinant RNF187/TRIM44-induced FNIP1 peptide displacement were performed by first incubating 100nM MBP-FEM1B with RNF187/TRIM44 [WT or mutants] in a dose response ranging from 0.013 to 2 uM [Extended Data Figure 1k] or 0.010 to 0.4uM [Extended Data Figure 4e] (final RNF187/TRIM44 concentration) for 20 minutes at room temperature. Subsequently, 12.5uL of FEM1B/RNF187/TRIM44 was mixed with 12.5uL of TAMRA-labeled FNIP1 peptide stock (5nM final) in a non-binding black 384 well plate protected from light, followed by gently rocking at room temperature for 30 minutes. For assays assessing binding of FEM1B and FEM1B mutants to a peptide comprising RNF187 residues 83-112 [ARDGPASEAALQLLCRADAGPLCAACRMAA], WT or mutant MBP-FEM1B was serial diluted to the indicated concentrations and 12.5uL of FEM1B was mixed with 12.5uL of RNF187 peptide (also 5nM final) as above. All assays were done in binding buffer (40mM HEPES 7.5, 150mM NaCl, 0.01% NP40, and 100μM TCEP). 10uM TPEN was added to the binding buffer for all assays utilizing TPEN treatment. All fluorescence polarization assays were performed using a Perkin Elmer 2104 Envision plate reader. All FP data was calculated from the average of three biological replicate mP values (1000*(S-G*P)/(S+G*P), S = 595s channel 2 and P = 595p channel 1, G=1.1) subtracted from peptide only wells. All graphs were generated using GraphPad Prism (GraphPad Software, Inc) using the specific binding fit with Hill slope equation.

### *In vitro* ubiquitylation assays

Recombinant CUL2-Rbx1-FEM1B-ElonginB/C complex was first subjected to a neddylation reaction. For each neddylation reaction (50 μL reaction volume), 5 μM recombinant CUL2-RBX1-FEM1B-ElonginB/C or control CUL2-RBX1 was incubated with 25 μM Nedd8, 0.5 μM UBA3, 1 μM UBE2M, 0.2 mM DTT and 1 x energy mix (150 mM creatine phosphate, 20 mM ATP, 20 mM MgCl2, 2 mM EGTA, pH to 7.5 with KOH) in UBA buffer (25 mM Tris-HCl, pH 7.5, 50 mM NaCl, 10 mM MgCl_2_) for 30 minutes at 30 °C. *In vitro* ubiquitylation assays were performed in 10 μl reaction volumes. For ubiquitylation of full length RNF187, 1 μM neddylated CUL2-RBX1-FEM1B-ElonginB/C or control neddylated CUL2-RBX1 was incubated with 0.5 μM recombinant RNF187/TRIM44 heterodimer [WT or mutants]. For ubiquitylation of FNIP1 peptide [2uM], CUL2^FEM1B^ was first incubated with recombinant RNF187/TRIM44 proteins or buffer for 5min with gently shaking at 30C. 0.25 μM E1, 2.5 μM UBE2R1, 1 mg/mL Ubiquitin, 1 mM DTT and 1.5 μl of energy mix (150 mM creatine phosphate, 20 mM ATP, 20 mM MgCl2, 2 mM EGTA, pH to 7.5 with KOH) in UBA buffer (25 mM Tris-HCl, pH 7.5, 50 mM NaCl, 10 mM MgCl2) were then immediately added, with 1x PBS added when necessary to reach a final volume of 10uL. Reactions were incubated for 1 hour at 30 °C with mild shaking, stopped with 10μl 2x urea sample buffer (150mM Tris 6.5, 6M urea, 6% SDS, 25% glycerol and bromophenol blue). TAMRA-labelled peptide ubiquitylation assays were analyzed by SDS-PAGE 4–20% gradient gels (Thermo Fisher, EC6026BOX) with fluorescence detection using a Protein Simple FluorChem M imager. RNF187 ubiquitylation reactions were analyzed by western blotting using anti-RNF187 (Fig. 3e) or anti-HA (Fig. 3f) primary antibodies and anti-rabbit horseradish peroxidase secondary antibody.

### Protein expression and purification

#### 6XHis-MBP-FEM1B WT and C186S Mutant

6xHis-MBP-TEV-FEM1B was expressed in LOBSTR-BL21(DE3)-RIL cells (Vector Laboratories, NC1789768) grown in LB broth medium at 37 °C to an OD_600_ of 0.6, induced with 0.3 mM isopropyl-β-d-1-thiogalactopyranoside (IPTG) and proteins were expressed at 16 °C overnight. Cell pellets were resuspended in cold lysis buffer (50mM HEPES 7.5, 250mM NaCl 1mM PMSF, 5mM β-mercaptoethanol, and 10mM Imidazole) supplemented with EDTA-free protease inhibitor cocktail and phenylmethylsulfonyl fluoride (PMSF), benzonase and lysozyme. Cells were lysed by sonication, and the supernatant was clarified by centrifugation (36000 x g, 1h). Supernatant was added to Ni-NTA slurry (Qiagen, 30210) and bound for 1h at 4°C. Beads were washed in wash buffer (50mM HEPES 7.5, 250mM NaCl, 5mM β-mercaptoethanol, 30mM imidazole) three times for 15min with rocking. Beads were eluted twice with 40mM HEPES 7.5, 150mM NaCl, 5mM β-mercaptoethanol, 250mM imidazole. Elutions were pooled and dialyzed overnight into buffer containing 40mM HEPES 7.5, 150mM NaCl, 5mM β-mercaptoethanol, and then ran on a HiLoad 16/600 Superdex 200pg (Cytiva, 28989335). Fractions corresponding to 6xHis-MBP-TEV-FEM1B were concentrated, aliquoted, and flash frozen.

#### TOM20 (62-117)-FEM1B-ElonginB/C

6xHis-MBP-TEV-FEM1B and Elongin B and C were co-expressed in LOBSTR cells grown in LB broth medium at 37 °C to an OD_600_ of 0.6, induced with 0.3 mM IPTG and proteins were expressed at 16 °C overnight. The purification proceeded as described above for 6xHis-MBP-TEV-FEM1B through the elution step. Elutions were combined, added to amylose resin (New England Biolabs, E8021L) and rocked at 4°C for 2 hours. The amylose resin was washed two times in 50 mM HEPES pH 7.5, 500 mM NaCl, 1 mM TCEP on a gravity column. Protein bound to amylose resin was resuspended in 3-fold molar excess of TOM20 (residues 62-117, purified as described previously) in 50 mM HEPES pH 7.5, 500 mM NaCl, 1 mM TCEP. Beads were incubated with TEV protease (1:50 w/w; produced in house by MacroLab, UC Berkeley) and gently mixed at 4°C overnight. The next day, the TEV elution was collected and added to washed amylose resin to remove uncleaved MBP-FEM1B and free cleaved MBP. MBP subtracted TEV elutions were run on a HiLoad 16/600 Superdex 200 pg column (Cytiva, 28989335). Fractions corresponding to TOM20 (62-117)-FEM1B-ElonginB/C were concentrated, aliquoted, and flash frozen.

#### RNF187-TRIM44

StrepII-SUMO-TEV-RNF187 FL and untagged TRIM44 [FL or ΔIDR] were co-expressed in LOBSTR cells grown in LB broth medium at 37 °C to an OD_600_ of 0.6, at which point the medium was supplemented with 100uM ZnCl_2_ as described previously for RING constructs ^73^. Cells were subsequently induced with 0.3 mM IPTG and proteins were expressed at 16 °C overnight. Cell pellets were resuspended in cold lysis buffer (50mM HEPES pH 7.5, 150mM NaCl 1mM PMSF, 5mM β-mercaptoethanol) supplemented with EDTA-free protease inhibitor cocktail and phenylmethylsulfonyl fluoride (PMSF), benzonase and lysozyme. Cells were lysed by sonication, and the supernatant was clarified by centrifugation (36000 x g, 1h). The supernatant was treated with BioLock reagent (1 ml per 40 ml lysate; IBA, 2-0205-050) for 20 min then incubated with Strep-Tactin XT 4Flow resin (IBA, 2-5010-010) for 1 hour with gentle rocking. Beads were loaded onto a gravity purification column (BioRad, 7374011), washed three times with ∼5-column volumes of buffer (50 mM HEPES pH 7.5, 250 mM NaCl, 2 mM DTT), and the protein was eluted twice in wash buffer containing 50 mM biotin. Eluates were pooled, incubated with TEV protease (1:50 w/w), and dialysed overnight against 2 L buffer (20 mM HEPES, pH 7.5, 150 mM NaCl, 1 mM TCEP). The cleaved protein was concentrated and purified by size-exclusion chromatography (20 mM HEPES, pH 7.5, 150 mM NaCl, 1 mM TCEP) on a Superdex 200 Increase 10/300 GL column (Cytiva, 28990944). The fractions were pooled, flash-frozen, and stored at −80 °C for future use. Purified RNF187 FL/TRIM44 FL was used for all *in vitro* assays, while RNF187 FL/TRIM44 ΔIDR was used for structure determination. RNF187 and/or TRIM44 FEM1B binding-deficient mutants were purified similarly, as was RNF187 4KR-HA for *in vitro* ubiquitylation assays.

#### CUL2-RBX1

6xHis-mysB-TEV-StrepII-CUL2 (Δ117-134) was expressed and purified as previously described^41^. Briefly, cell pellets were lysed by sonication in 50 mM Tris, pH 8.0, 250 mM NaCl, 20 mM imidazole, 2 mM MgSO4, 5 mM β-mercaptoethanol, benzonase nuclease, EDTA-free cOmplete protease inhibitor cocktail and lysozyme. After centrifugation (36000 x g, 1h), the cleared cell lysate was added to Ni-NTA resin, washed with lysis buffer containing 2 M NaCl, and then with lysis buffer containing 20 mM imidazole. The protein complex was eluted with 250 mM imidazole, and the 6xHis-tag was cleaved at 4 °C overnight with TEV protease (∼1:50 w/w). The solution was incubated with StrepTactin 4Flow XT resin (IBA, 2-5010) for 1 hour in batch on a nutator in 50 mL conical tubes. Beads were loaded onto a gravity purification column (BioRad, 7374011), washed once with ∼5-column volumes of buffer (50 mM HEPES, pH 7.5, 250 mM NaCl, 2 mM DTT), and the protein was eluted in buffer containing 50 mM biotin. The eluate was concentrated and further purified by size-exclusion chromatography (20 mM HEPES, pH 7.5, 150 mM NaCl, 1mM TCEP) on a Superdex 200 Increase 10/300 GL column (Cytiva). The fractions were pooled, flash-frozen, and stored at −80 °C for future use.

#### CUL2-Rbx1-FEM1B-ElonginB/C complex for *in vitro* ubiquitylation assays

The purified TOM20 - FEM1B-Elongin B/C complex was mixed with purified CUL2-Rbx1 in a 1:1 ratio. Subsequently, the complex was purified by size-exclusion chromatography (20 mM HEPES, pH 7.5, 150 mM NaCl, 1 mM TCEP) on a Superose 6 10/300 GL column (Cytiva, 29091596). The fractions were pooled, flash-frozen, and stored at −80 °C for future use.

#### CUL2-Rbx1-FEM1B-ElonginB/C-RNF187 1-135 complex for structure determination [dimer]

StrepII-SUMO-TEV-RNF187 [1-135], 6xHis-MBP-TEV-FEM1B and Elongin B and C were co-expressed in LOBSTR cells grown in LB broth medium at 37 °C to an OD_600_ of 0.6, at which point the medium was supplemented with 100uM ZnCl_2_. Cells were subsequently induced with 0.4 mM IPTG and proteins were expressed at 16 °C overnight. Downstream steps followed the same procedure as purification of the RNF187/TRIM44 heterodimer until overnight TEV cleavage (∼1:50 w/w) and dialysis. No imidazole was present in any buffer as high concentrations of imidazole disrupted complex formation between RNF187 and FEM1B. Prior to TEV addition, 3-fold molar excess of TOM20 (residues 62-117, purified as described previously) in 50 mM HEPES pH 7.5, 500 mM NaCl, 1 mM TCEP was added to the pooled elution.

Following overnight TEV cleavage and dialysis, the dialyzed eluate was collected and added to washed amylose resin to remove uncleaved MBP-FEM1B and free cleaved MBP. MBP subtracted TEV elutions were run on a Superdex 200 Increase 10/300 column (Cytiva). The purified FEM1B-ElonginB/C-RNF187 1-135 complex was incubated with a 2-fold molar excess of Cul2/RBX1 (20 mM HEPES pH 7.5, 150 mM NaCl, 1 mM TCEP) for two hours and applied to a Superose 6 10/300 increase SEC column (Cytiva) in cryo-EM buffer (20 mM HEPES, pH 7.5, 150 mM NaCl, 1mM TCEP). The full complex was concentrated to around 8 mg/mL and used immediately for cryo-EM grid preparation.

#### CUL2-Rbx1-FEM1B-ElonginB/C-RNF187 FL/TRIM44 ΔIDR complex for structure determination [monomer]

TOM20 (62-117)-FEM1B-ElonginB/C was purified as described above and mixed with a 3-fold molar excess of RNF187 FL-TRIM44 ΔIDR (purified in parallel) for two hours at 4° C. Subsequently, the complex was purified by size-exclusion chromatography (20 mM HEPES, pH 7.5, 150 mM NaCl, 1 mM TCEP) on a Superdex 200 Increase 10/300 column (Cytiva). The purified TOM20 (62-117)-FEM1B-ElonginB/C-RNF187 FL/TRIM44 ΔIDR complex was incubated with a 2-fold molar excess of Cul2/RBX1 (20 mM HEPES pH 7.5, 150 mM NaCl, 1 mM TCEP) for two hours at 4° C and applied to a Superose 6 10/300 increase SEC column (Cytiva) in cryo-EM buffer (20 mM HEPES, pH 7.5, 150 mM NaCl, 1mM TCEP). The full complex was concentrated to around 7 mg/mL and used immediately for cryo-EM grid preparation.

### Cryo-EM sample preparation, data collection and analysis

Cryo-EM samples were mixed with a final concentration of 0.02% (w/v) fluorinated octylmaltoside (Anatrace, O310F) immediately before cryo-freezing to prevent protein denaturation at the air–water interface. 2.6 μL of the sample was subsequently applied to a glow-discharged 300-mesh Quantifoil R1.2/1.3 grid and incubated for 15 s before being blotted and plunge-vitrified in liquid ethane cool-protected by liquid nitrogen. Grid freezing was performed using a Mark IV Vitrobot (Thermo Fisher Scientific) system operating at 12 °C and 100% humidity.

Cryo-EM data were collected using 300 kV Titan Krios G3 microscopes (Thermo Fisher Scientific) equipped with a BIO Quantum energy filter (slit width 20 eV). Data were collected using SerialEM software at a nominal magnification of 105,000x with a pixel size of 0.42 Å/pixel or 0.414 Å/pixel. Movies were recorded using a 6k x 4k Gatan K3 Direct Electron Detector operating in super-resolution CDS mode. Each movie was composed of 40 subframes with a total dose of 50 e^-^/A^2^, resulting in a dose rate of ∼1.25 e^-^/A^2^*sec. Data processing, including motion correction, CTF estimation, particle picking, 2D class averaging, and 3D refinement, was performed using cryoSPARC v.5.0 workflow, using mostly default settings. All movies were 2x binned and patch motion corrected. After particle picking and several iterations of 2D class averaging, the initial 3D volume was calculated using several rounds of *ab initio* 3D reconstruction and classification. Selected particles were then used for non-uniform 3D refinements. Default *B*-factor sharpening or local filtering was used to generate the final sharpened maps. Reported resolution is based on the corrected masking value for the gold-standard FSC from refinements in cryoSPARC.

### Model building and structural analysis

The atomic models of the monomeric TOM20-CUL2^FEM1B^-RNF187-TRIM44ΔIDR and dimeric TOM20-CUL2^FEM1B^-RNF187 1-135 complexes were built based on a published structure of the CUL2^FEM1B^ complex (PDB 8WQB). The initial model for the RNF187/TRIM44ΔIDR heterodimer was generated using Alphafold3 ^74^ by specifying 1 chain of RNF187 (full length) and 1 chain of TRIM44 (residues 161-326). The model was fitted into the cryo-EM density map in ChimeraX (v1.9) ^75^, with protein secondary structures, including α-helices and β-strands, fitted into the EM density. The Alphafold3 structure of RNF187 1-135 was fitted into the FEM1B-RNF187 1-135 local refinement cryo-EM density map in ChimeraX (v1.9), and model regions without adequate density in the unsharpened map were deleted. Regions with divergences between the Alphafold3 structure and experimental density were manually built into the map. Key residues located at the FEM1B/RNF187 or FEM1B/TRIM44 interface were identified and subsequently validated using in vitro biochemical and cell-based assays. Structural presentations were prepared using ChimeraX (v1.9). The Rnf187 1-135-bound FEM1B structure was superimposed onto the CUX1 C-degron-bound FEM1B structure (PDB: 8WQI) in ChimeraX v1.9 using MatchMaker, aligning on the C-terminal region (residues 312–627). The N-terminal region (residues 1–310) was then fit independently, and the rigid-body rotation relating the two N-terminal positions was calculated with the ChimeraX measure rotation command. For the composite model of CUL2^FEM1B^-RNF187-TRIM44 ΔIDR/E2-Ub shown in Figure 3B, a Cryo-EM structure containing CUL2-RBX1-UBE2R2-donor Ub (PDB: 8PQL) was aligned to the complex via RBX1.

### CRISPR-Cas9 genome editing

To generate CRISPR knockout *TRIM44* and *RNF187* lines in HEK293T cells [wild-type or previously generated ΔFEM1B or endogenously 3X-FLAG tagged FEM1B], we used a mixture of three optimized sgRNAs (Gene Knockout Kit v.2, Synthego). RNPs were assembled in a 10 μL reaction of 1.3 μl sgRNA mixture (100 μM stock) and 3.2 μl Cas9-NLS protein (40 μM stock; produced by the University of California, Berkeley (UC Berkeley) MacroLab) incubated in Cas9 buffer (20 mM HEPES 7.5, 150 mM KCl, 10% glycerol, 1 mM TCEP).for 10 min at room temperature. Ribonucleoproteins (RNPs) were nucleofected into 5 × 10^5^ cells resuspended in Lonza SF solution (Lonza, V4XC-2032) using a Lonza 4D Nucleofector X-unit and pulse code CM-130. Cells were allowed to sit in nucleofection strip for 10 minutes after which they were resuspended in 75uL prewarmed media and plated into 1-wells of a 12-well plate. Cells were recovered for 3 days and then clonally selected by single-cell dilution in 96-well plates. Clones were assessed for knockout by western blotting in both untreated and + MLN4924 conditions to confirm the complete absence of protein product. Double CRISPR knockout TRIM44-RNF187 lines in parental HEK293T, ΔFEM1B, or endogenously 3X-FLAG tagged FEM1B were established by initial nucleofection with Cas9 RNPs targeting RNF187. Cells were recovered for three days and then were subject to secondary nucleofection with Cas9 RNPs targeting TRIM44. Cells were recovered again for three days and then clonally selected once by single-cell dilution in 96-well plates, to minimize clonal rewiring effects. Single clone validation was performed as described above.

A similar editing strategy was employed for endogenous knock-in generation via homology directed repair, except that a single sgRNA was used and 1 μl Alt-R HDR single-stranded oligodeoxynucleotide (ssODN) donor template (100 μM stock) was included in the nucleofection mixture added after RNP formation. To enhance HDR efficiency Alt-R™ HDR Enhancer V2 (IDT, 10007910) was added to cells within the 12 well plate at 1.1 uM for a maximum of 16 hours, after which the media was exchanged. The genomic DNA was extracted from single cell clones using QuickExtract solution (Biosearch Technologies, QE905T), followed by PCR of a fragment around the edit locus, and validation by Sanger sequencing. All guide RNA and HDR template sequences for endogenous knock-in were designed and obtained using IDT.

RNF187^4KR^ cells were made in a two-step procedure similar to the generation of double knockout TRIM44 and RNF187 lines, in which RNF187^K169R/K170R^ bulk edited cells were first generated. After recovery for three days, bulk edited cells were subject to secondary nucleofection to ensure editing of RNF187 K223 and K224. Cells were recovered again for three days and then clonally selected once by single-cell dilution in 96-well plates, to minimize clonal rewiring effects. PCR of each edit locus was performed, and each edit was validated by Sanger sequencing.

sgRNA sequences: *RNF187* gene knockout (gKO) 1: 5’-TCGGCGCGCACCGGTTCCCG-3’; *RNF187* gene knockout gKO 2: 5’-GCTTCTGGGCCGAGGAGGAC-3’; *RNF187* gene knockout gKO 3: 5’-GGGGCCCGCAGGGAGCGCCA-3’; *TRIM44* gene knockout gKO 1: 5’-CACCCACATGGCCTCTGGAG-3’; *TRIM44* gene knockout gKO 2: 5’-CTACTGCCGCCGCCATGCCG-3’; *TRIM44* gene knockout gKO 3: 5’-TGACGAGTGCGAGCCCGACG-3’; RNF187^CTG/ATG^: 5’-GGGGCCCGCAGGGAGCGCCA-3’; RNF187^K169R/K170R^: 5’-CGTGATGGACCGTAGGAAGA-3’; RNF187^K223R/K224R^: 5’-GGAGAAGAAGCATCGCAACC-3’

ssODN sequences:

RNF187^CTG/ATG^: 5’-CGTCCTGTTGCTGGTCTCCGTCCGGTCGCCGGCCGTCTAGGTCTCCGGCCCTCCCCAGCCGCTCCTGCGCCCTTGCCGGCCCCGCCGCCCGCAGCCATGGCGCTCCCTGCGGGCCCCGCCGAGGCCGCCTGCGCCCTGTGCCAGCGCGCGCCCCGGGAACCGGTGCGCGCCGACTGCGGCCACCGCTTCTGTCGG-3’;

RNF187^K169R/K170R^: 5’-TGGGGAGGGTGGGTGAGGACACAGGTCTTTTCCTGCCACCCGTTTGCAGGGACACGTGATGGACCGTAGGCGGAGGGCACTGACCGACTACAAGAAGCTGCGGGCCTTCTTTGTGGAGGAGGAGGAGCATTTCCTGCAGGAGGCTG-3’;

RNF187^K223R/K224R^: 5’-CCCTGAGGACGAGCTGGCTGACCCCACTGAGCGGTTCAGGTCACTGCTGCAGGCGGTCTCGGAGCTGGAGCGGAGGCATCGCAACCTGGGCCTCAGCATGCTGCTGCAGGTGCGGGAGCCCCGCTGGGTCTGCCCACCATCGGGCCAGGGTGG -3’

### Antibodies

The following antibodies were used for immunoblot analyses: anti-Flag (mouse, clone M2, Sigma-Aldrich, F1804; dilution 1:1000); anti-Flag (rabbit, Cell Signaling Technology (CST), 2368, dilution 1:5,000); anti-HA (rabbit, CST, C29F4; dilution 1:5,000); anti-V5 (rabbit, CST, D3H8Q, dilution 1:5000); anti-α-tubulin (mouse, DM1A, Calbiochem, CP06; dilution 1:20,000); anti-vinculin (rabbit, CST, 4650, 1:2000); anti-CUL2 (rabbit, Bethyl, A302-476A, 1:5000); anti-FNIP1 (rabbit, Abcam, ab134969, 1:1000); anti-FEM1B (rabbit, Proteintech, 11030-1-AP, 1:2000); anti-BACH1 (rabbit, Proteintech, 14018-1-AP, 1:2000); anti-COA4 (rabbit, Proteintech, 30721-1-AP, 1:2000); anti-TRIM44 (mouse, Abcam, ab236422, 1:1000); anti-RNF187 (rabbit, Sigma-Aldrich, HPA030098, 1:1000); goat anti-rabbit IgG (H+L) HRP (Vector Laboratories, PI-1000-1, 1:5000), sheep anti-mouse IgG (H+L) HRP (Sigma, A5906, 1:5000), goat anti-mouse IgG light-chain-specific HRP conjugated (Jackson Immunoresearch, 115-035-174, 1:5000). The following antibodies were used in this study for immunofluorescence: anti-Flag (mouse, clone M2, Sigma-Aldrich, F1804, dilution 1:1000); anti-Flag (rabbit, Cell Signaling Technology (CST), 2368, dilution 1:5,000); anti-HA (rabbit, CST, C29F4, dilution 1:5,000); anti-V5 (rabbit, CST, D3H8Q, dilution 1:5000); secondary antibody goat anti-rabbit AF647 (Thermofisher, A21245, dilution 1:500); secondary antibody goat anti-mouse AF488 (Thermofisher, A32723, dilution 1:500).

### Small-scale immunoprecipitation

Small-scale immunoprecipitation experiments were conducted using transfected HEK293T cells expressing pCS2+ based constructs or using endogenously 3X-FLAG tagged FEM1B HEK293T cells [Extended Data 4b, c, g; Extended Data Figure 5h]. For MLN4924 treatment, cells were treated with 1μM MLN4924 for 16 hours immediately prior to harvesting. For leucine starvation treatments, the original media was aspirated, cells were washed in DPBS, and leucine-free medium was added for 12 hours. Cells were collected from one 10-cm plate per condition (transfected cells) or 3 15-cm plate per condition (endogenous 3X-FLAG FEM1B cells) by aspirating medium, scraping and washing in cold DPBS, and pellets were flash-frozen in liquid nitrogen or immediately processed. Cell pellets were lysed in lysis buffer (30 mM HEPES-NaOH pH 7.5, 150 mM NaCl, 5 mM MgCl2, 0.1% NP40) supplemented with EDTA-free protease inhibitors (Roche, 11873580001), PhosStop phosphatase inhibitors (Roche, 4906845001) and benzonase (Millipore, 70746) on ice. Lysates were nutated for 30 minutes at 4°C and cleared by centrifugation for 30 minutes at 21000xg at 4°C. Sample protein concentration was quantified and normalized using Pierce 660 nm Protein Assay reagent (Thermo Fisher Scientific, 22660). 5% of samples was set aside as input and the rest was added to 20uL of ANTI-FLAG® M2 Affinity Agarose Gel slurry (Sigma-Aldrich, A2220) and nutated for 1-2 hours at 4°C. Beads were washed three times in lysis and eluted in 2x urea sample buffer (120 mM Tris pH 6.8, 4% SDS, 4 M urea, 20% glycerol and bromophenol blue) containing 5% BME and analyzed by western blotting. Images were captured using a ProteinSimple FluorChem M device.

### Western blotting

For western blot analysis of whole cell lysates, cells were collected at indicated time points by washing in PBS, pelleting and snap freezing. Cells were lysed in lysis buffer + supplements as described above for small-scale immunoprecipitation experiments. Samples were then normalized to protein concentration using Pierce 660 nm Protein Assay reagent (Thermo Fisher, 22660). Next, 2× urea sample buffer containing 5% BME was added to the samples. SDS–PAGE and immunoblotting were performed using the indicated antibodies. Images were captured using a ProteinSimple FluorChem M device.

### Large-scale immunoprecipitation for mass spectrometry proteomics

Single immunoprecipitation–mass spectrometry (IP–MS) experiments were conducted using endogenously 3X-FLAG tagged FEM1B HEK293T cells [WT and ΔTRIM44/RNF187 backgrounds]. For the immunoprecipitation of 3X-FLAG FEM1B cells under replete or leucine starvation conditions, initial media was removed, cells were washed 2X in DPBS, and either replete or leucine starvation medium was added to 80x 15cm plates, respectively, for 12 hours. Two hours prior to harvesting, 0.2uM MLN4924 was added to all plates to trap CUL2^FEM1B^ substrates. All additional endogenous 3X-FLAG FEM1B immunoprecipitations utilized 50x 15 cm plates. When specified, cells were treated with 1μM MLN4924 for 16 hours immediately prior to harvesting. Cell pellets were lysed in 4X pellet volume of IP buffer and the IP was carried out as described above with 125µl of anti-FLAG resin. After three washes with IP buffer, three additional washes with DPBS were performed to remove detergent. For the FEM1B (3X FLAG) and TRIM44 (HA) sequential immunoprecipitation, 30x 15cm of HEK293T cells per condition were transfected using pCS2+ based constructs to express FEM1B (WT or L597A), TRIM44, and RNF187. Following lysis as described above, supernatant was first bound to 100uL of ANTI-FLAG M2 Affinity Agarose Gel slurry, washed three times in lysis buffer and eluted in lysis buffer containing 500 ug/mL Flag peptide (Millipore, #F4799). Eluate was then incubated with 60 uL of EZview HA resin (Sigma-Aldrich, E6779) and bound at 4°C nutating for 90 minutes, followed by three washes in lysis buffer. A further three DPBS washes were performed after washes in lysis buffer. For all samples, remaining liquid was removed with a gel loading pipette tip and the beads were flash-frozen in liquid N_2_ and sent to further processing at the Biomolecular Mass Spectrometry Facility at the University of California, San Diego.

### Mass Spectrometry-based Proteomics

#### Immunoprecipitation Mass Spectrometry

Flag-M2 beads from immunoprecipitations were diluted in TNE (50 mM Tris pH 8.0, 100 mM NaCl and 1 mM EDTA) buffer. RapiGest SF reagent (Waters, 186008090) was added to the mix to a final concentration of 0.1%, and the samples were boiled for 5 min. TCEP was added to 1 mM (final concentration) and the samples were incubated at 37 °C for 30 min. Subsequently, the samples were carboxymethylated with 0.5 mg ml^−1^ iodoacetamide for 30 min at 37 °C followed by neutralization with 2 mM TCEP (final concentration). The protein samples were then digested with trypsin (trypsin:protein ratio, 1:50) overnight at 37 °C. RapiGest was degraded and removed by treating the samples with 250 mM HCl at 37 °C for 1 h followed by centrifugation at 14,000 rpm for 30 min at 4 °C. The soluble fraction was then added to a new tube and the peptides were extracted and desalted using C18 desalting columns (Thermo Fisher Scientific, PI-87782). Peptides were quantified using the BCA assay and a total of 1 μg of peptides were injected for LC–MS analysis.

Trypsin-digested peptides were analysed by ultra-high-pressure liquid chromatography (UPLC) coupled with tandem mass spectroscopy (LC–MS/MS) using nano-spray ionization. The nanospray ionization experiments were performed using a TimsTOF 2 pro hybrid mass spectrometer (Bruker) interfaced with nanoscale reversed-phase UPLC (EVOSEP ONE). The Evosep method of 30 samples per day was performed using a 10 cm × 150 μm reversed-phase column packed with 1.5 μm C18-beads (PepSep, Bruker) at 58 °C. The analytical columns were connected with a fused silica ID emitter (10 μm inner diameter, Bruker Daltonics) inside a nanoelectrospray ion source (captive spray source, Bruker). The mobile phases comprised 0.1% formic acid as solution A and 0.1% formic acid/99.9% acetonitrile as solution B. The MS settings for the TimsTOF Pro 2 were as follows: the DIA-PASEF method for proteomics. The values for mobility-dependent collision energy were set to 10 eV. No merging of TIMS scans was performed. The ion mobility (IM) was set between 0.85 (1/k0) and 1.3 (1/k0) with a ramp time of 100 ms. Each method includes one IM window per DIA-PASEF scan with variable isolation window at 20 amu segments; 34 PASEF MS/MS scans were triggered per cycle (1.38 s) with a maximum of 7 precursors per mobilogram. Precursor ions in an m/z range of between 100 and 1,700 with charge states ≥3+ and ≤8+ were selected for fragmentation. Protein identification and label-free quantification were performed using Spectronaut 18.0 (Biognosys). Data analysis: For proteomics experiments presented in Figure 1E and Extended Data Figure 1E, results were filtered against an untagged HEK293T control sample after DIA analysis. For initial filtering, proteins enriched ≥4X (immunoprecipitated samples / control sample) were kept for further analyses. NaN values were replaced by 0.1. Next, contaminant proteins were excluded from the analysis if they appeared in ≥25% of datasets in the CRAPOME database ^76^. Detected intensities were normalized to bait and plotted (log_2_ transformed then plotted for Extended Data Figure 1E). For the proteomics experiment assessing RNF187/TRIM44 gated interactions of CUL2^FEM1B^ presented in Extended Data Figure 1H, samples were run as technical triplicates on the mass spectrometer. Values relative to the average DIA quantity of untreated samples are displayed as a heat map for a subset of known and validated FEM1B substrates as well as core components CUL2^FEM1B^ complex. For the FLAG–FEM1B [WT or L597A]/TRIM44-HA sequential immunoprecipitations, DIA protein quantity for candidate hits from both experiments was normalized to that measured for the FEM1B bait. Results were filtered against a negative control sample, with NaN values replaced by 0.1; proteins detected in the control sample were considered non-specific and removed from the analysis, with the exception of CUL2, which was retained as a core component of the CUL2–FEM1B complex. The resulting gene list was compared to the CRAPome database of common mass spectrometry contaminants, and hits that were found in ≥25% of database experiments were removed from the analysis.

### Whole Cell Lysate Mass Spectrometry

#### Sample Preparation

WT 293T cells were seeded on 10cm plates at a density of 1.5 million cells per plate with 3 biological replicates per condition. Upon reaching 80% confluency, media was aspirated, cells were washed 2X with dPBS, and either replete media or media lacking leucine was added for 8 hours. Cells were then immediately harvested by cell scraping in cold PBS, spun down, and snap frozen in liquid nitrogen. Samples were further prepared at the Biomolecular Mass Spectrometry Facility at the University of California, San Diego. Samples were reconstituted in 200ul of 6M Guanidine -HCl. The samples were then boiled for 10 minutes followed by 5 minutes cooling at room temperature. The boiling and cooling cycle was repeated for a total of 3 cycles. The proteins were precipitated with addition of methanol to final volume of 90% followed by vortex and centrifugation at maximum speed on a benchtop microfuge (14000 rpm) for 10 minutes. The soluble fraction was removed by flipping the tube onto an absorbent surface and tapping to remove any liquid. The pellet was suspended in 200ul of 8 M Urea made in 100mM Tris pH 8.0. TCEP was added to final concentration of 10 mM and Chloro-acetamide solution was added to final concentration of 40 mM and vortexed for 5 minutes. 3 volumes of 50mM Tris pH 8.0 were added to the sample to reduce the final urea concentration to 2 M. Trypsin was added in 1:50 ratio and incubated at 37C for 12 hours. The solution was then acidified using TFA (0.5% final concentration) and mixed. The sample was desalted using C18-StageTips (Thermo) as described by the manufacturer protocol. The peptide concentration of sample was measured using BCA. 1 μg of each sample were used for DIA analysis.

#### DIA Acquisition

1 μg of peptides for each sample was analyzed by ultra-high pressure liquid chromatography (UPLC) coupled with tandem mass spectroscopy (LC-MS/MS) using nano-spray ionization. The nanospray ionization experiments were performed using a TimsTOF HT pro hybrid mass spectrometer (Bruker) interfaced with nano-scale reversed-phase UPLC (EVOSEP ONE). Evosep method 15 samples per day was utilized using a 15 cm × 150 μm reverse-phase column packed with 1.5 μm C18-beads (PepSep, Bruker) at 58 °C. The analytical columns were connected with a fused silica ID emitter (10 μm ID; Bruker Daltonics) inside a nanoelectrospray ion source (Captive spray source; Bruker). The mobile phases comprised 0.1% FA as solution A and 0.1%

FA/99.9% ACN as solution B. The mass spectrometry setting for the TimsTOF Pro HT are as following: dia-PASEF method for standard proteomics. The values for mobility-dependent collision energy ramping were set to 95 eV at an inversed reduced mobility (1/k 0) of 1.6 V s/cm 2 and 23 eV at 0.73 V s/cm 2. Collision energies were linearly interpolated between these two 1/k 0 values and kept constant above or below. No merging of TIMS scans was performed. Target intensity per individual dia-PASEF precursor was set to 20 000. The scan range was set between 0.6 and 1.6 V s/cm 2 with a ramp time of 166 ms. 10 PASEF MS/MS scans were triggered per cycle (1.17 s) with a maximum of seven precursors per mobilogram. Precursor ions in an m/z range between 100 and 1700 with charge states ≥3+ and ≤8+ were selected for fragmentation. Active exclusion was enabled for 0.4 min (mass width 0.015 Th, 1/k 0 width 0.015 V s/cm 2). Peptide DIA quantifications were carried out using Spectronaut (Biognosys). Data Analysis: Protein groups without an assigned gene symbol were removed, leaving 7,572 groups. Missing values were imputed per run: for each sample, the mean of the lowest 1% of that sample’s recorded protein intensities (73–75 measurements per sample) was computed and assigned to every missing value in that sample. Protein groups were retained only where the number of missing values within each condition was 0 or 3: those with one or two missing values in either condition were excluded as partially missing, while those absent from all three replicates of a condition were retained as on/off cases. Intensities were log_2_-transformed and compared between conditions by Welch’s unequal-variance t-test; log_2_-fold change is expressed as leucine starvation relative to replete. Whole-cell proteomics in Extended Data Figure 5d were re-analyzed from McMinimy et al. ^38^.

### KGG Ubiquitin Profiling

#### Sample Preparation

Cell pellets were lysed in denaturing buffer containing 8M urea, 150mM NaCl, 50mM HEPES pH 8.0, complete-mini (EDTA-free) protease inhibitor (Roche), phosphatase inhibitor (PhosSTOP, Roche), and benzonase nuclease (Sigma-Aldrich). Lysates were high-speed centrifuged (18,000 × g, 15 min) to remove insoluble material, and protein concentrations were determined by bicinchoninic acid assay. 3.3 mg of protein lysate per sample was taken forward for cysteine disulfide reduction (4.1 mM dithiothreitol, 60 min at 37°C) and alkylation (9.1 mM iodoacetamide, 15 min at room temperature), and then diluted 4-fold with 50mM HEPES prior to enzymatic digestion. Overnight digestion proceeded at 37°C using a combination of lysyl-endopeptidase (Wako) and sequencing grade trypsin (Promega), both at an enzyme-to-protein ratio of 1:50, the latter added 3 h post-incubation with the former. Resultant peptides were acidified with 20% TFA to a final concentration of 1% and clarified via high-speed centrifugation (18,000 × g, 10 min) prior to desalting via C18 Sep-Pak solid phase extraction (Waters). Concentrations of eluted peptides were determined via quantitative colorimetric assay (Pierce), and 1.5 mg of each sample was reserved for KεGG profiling and lyophilized to dryness.

### KεGG Immunoaffinity Enrichment and Fractionation

Lyophilized samples were reconstituted in 1 mL of 1X detergent-containing IAP buffer (Cell Signaling Technology) for immunoaffinity enrichment. Enrichment for peptides containing diglycine-modified lysine residues (KεGG) was performed at 4°C on a MEA2 automated purification system (Phynexus) using 1 mL Phytips (Phynexus) packed with 20 µL ProPlus resin coupled to 200 µg of anti-K-εGG antibody (Cell Signaling Technology). Phytip columns were equilibrated for 2 cycles (1 cycle = aspiration and dispensing, 0.9 mL, 0.5 mL/min) with 1 mL 1X IAP buffer prior to peptide contact. Phytip columns were incubated with peptides for 16 cycles of capture, followed by 6 cycles of wash (2× with 1 mL 1X IAP buffer and 4× with 1 mL water). Captured peptides were eluted with 60 µL 0.15% TFA across 8 cycles (aspirated/dispensed volume: 0.06 mL).

Enriched peptides were prepared for multiplexed quantitative analysis as previously described with adjustments for 16-plex TMTPro ^77^. Eluates containing enriched KεGG peptides were desalted using self-packed C18 StageTips, speedvac-dried to completion, and reconstituted in 25 µL 200 mM HEPES pH 8.0 for isobaric labeling with 16-plex TMTPro reagents (ThermoFisher). Fifteen of the 16 tags were utilized (TMT-126 to TMT-133C) corresponding to 15 samples. Each vial of TMT reagent was thawed for 5 min at room temperature, spun down using a benchtop centrifuge, and resuspended in 25 µL of anhydrous ACN. To each eluate, 7 µL of TMT reagent was added. After 1 h incubation at room temperature, the reaction was quenched by the addition of 4 µL of 5% hydroxylamine for 15 min. Labeled peptides were combined, dried by vacuum centrifugation, and resolubilized in 0.15% TFA for high-pH reversed-phase fractionation using a commercially available kit (ThermoFisher). Fractionation was performed according to the manufacturer’s protocol with a modified elution scheme where 11 fractions were collected (F1: 13.5% ACN, F2: 15% ACN, F3: 16.25% ACN, F4: 17.5% ACN, F5: 20% ACN, F6: 21.5% ACN, F7: 22.5% ACN, F8: 23.75% ACN, F9: 25% ACN, F10: 27.5% ACN, and F11: 30% ACN) and pooled into 6 final fractions (F1+F6, F2+F7, F8, F3+F9, F4+F10, F5+F11). Peptides were lyophilized and resuspended in 5 µL solvent A (2% ACN / 0.1% formic acid [FA]) for LC-MS/MS analysis.

### nLC-MS/MS Analysis

nLC-MS/MS analysis was performed for each fraction on an Orbitrap Eclipse mass spectrometer (ThermoFisher) coupled to a Dionex Ultimate 3000 RSLCnano Proflow system (ThermoFisher) equipped with an Aurora Series 25 cm × 75 µm I.D. column (IonOpticks). Low-pH reversed-phase separation was performed at 300 nL/min on a 150 min two-step linear gradient where solvent B (0.1% FA / 98% ACN / 2% water) was ramped from 4% to 30% over 135 min and then from 30% to 50% over 15 min (total run time: 185 min). For these analyses, real-time searching against a human database was employed using an in-house instrument API program called InSeqAPI ^78,79^. Intact peptides were surveyed in the Orbitrap (250% normalized AGC target, 120,000 resolution), and the top 10 peptides were selected for MS2 fragmentation (150% normalized AGC target; CID, 30 NCE) and analyzed in the ion trap. Synchronous-precursor-selection (SPS) MS3 scans were analyzed in the Orbitrap at 50,000 resolution, with the top 8 most intense ions in the MS2 spectrum subjected to HCD fragmentation at a normalized collision energy of 45%, an AGC target of 3.0 × 10⁵, and a maximum injection time of 400 ms.

### Data Processing and Statistical Analysis

MS/MS spectra were searched using COMET against a concatenated target-decoy database of human proteins (UniProt downloaded January 2023) containing common contaminant sequences. Search parameters included trypsin cleavage with an allowance of 2 missed cleavage events, a peptide mass tolerance of 20 ppm, and recommended fragment ion settings for low-resolution MS/MS with a fragment ion bin tolerance and bin offset of 1.0005 and 0.4, respectively. Searches permitted variable modifications of methionine oxidation (+15.9949 Da), diglycine-modified lysine (+114.043 Da), and TMT-labeled tyrosine (+304.20715 Da), with static modifications for cysteine carbamidomethylation (+57.0215 Da) and TMT tags on lysine residues and peptide N-termini (+304.20715 Da). A false discovery rate (FDR) of 1% was applied at the peptide level to filter peptide-spectrum matches (PSMs). TMT reporter ions produced by the TMT tags were quantified with an in-house software package known as Mojave by calculating the highest peak within 20 ppm of theoretical reporter mass windows and correcting for isotope purities ^80^.

The R package MSstatsTMT (v.2.0.1) was used to preprocess PSM-level quantification prior to statistical analysis and perform differential abundance analysis ^81^. MSstatsTMT estimated log₂(fold change) and the standard error using a linear mixed-effects model. The inference procedure was adjusted by applying an empirical Bayes shrinkage. To test the two-sided null hypothesis of no changes in abundance, model-based test statistics were compared to the Student’s t-distribution with degrees of freedom appropriate for the dataset. Resulting p-values were adjusted to control the FDR using the Benjamini–Hochberg method.

### Whole-genome CRISPR synthetic lethality analysis

MV411 CRISPR screen data from Heider et al. ^41^ was reanalyzed to identify candidate amino acid metabolism genes that were synthetic lethal or protective in ΔFEM1B cells compared with WT cells. Combo CasTLE analysis was used to enhance statistical power and reliability of hits (two distinct ΔFEM1B clones). For analysis of each amino acid, twenty amino acid gene sets were assembled comprising the respective metabolic and transport genes for each amino acid. Each set’s casTLE Effect values were compared with those of all 18,814 scored genes by two-sided Mann–Whitney U test with Benjamini–Hochberg correction across the twenty sets. Leucine was the only set reaching nominal significance (directed-set mean Effect −0.840, P = 0.016).

### Ribosome Profiling

#### Sample Preparation

Ribosome profiling was performed as previously described ^82^. Three 10 cm plates of wild-type or RNF187^ATG^ cells were used for each condition. Upon reaching 80% confluency, media was aspirated, cells were washed 2X with dPBS, and either replete media or media lacking leucine was added for three hours. Immediately prior to harvesting, cells underwent 1 min treatment with 100 μg/ml cycloheximide in DMSO at 37 °C. Cells for each condition were harvested, pooled, and lysed in ice-cold lysis buffer [20mM Tris pH 7.4, 150mM NaCl, 5mM MgCl2, 1mM DTT, 100 μg/ml cycloheximide, 1% v/v Triton X-100 and 25 U/ml Turbo DNase I]. Cell lysates were triturated ten times through a 26-gauge needle and clarified by centrifugation.

#### Sample Processing and Analysis

Lysate supernatants were treated with RNase I to digest unprotected RNA and generate ribosome-protected fragments. Following RNase digestion, ribosomes were isolated by ultracentrifugation through a sucrose cushion. RNA was extracted from the ribosome pellets, and ribosome-protected fragments were size-selected by gel electrophoresis. Sequencing libraries were prepared by linker ligation, reverse transcription, and PCR amplification, followed by high-throughput sequencing. Sequencing reads were processed using a custom Snakemake pipeline. Adapter sequences were trimmed using fastx_clipper, and reads aligning to ribosomal RNA (rRNA) were removed using Bowtie2. The remaining reads were aligned to the human reference genome (GRCh38) using STAR. Only uniquely mapped reads were retained, followed by sorting and indexing using SAMtools. Gene annotations from GENCODEv35 were used for downstream analysis. Ribosome footprint periodicity was assessed using fp-framing, and gene-level ribosome occupancy was quantified using fp-count with A-site offsets. Strand-specific coverage tracks were generated using wiggle-track for downstream visualization.

Each leucine-starved library was scaled to the sequencing depth of the replete library of the same genotype (×0.926 for WT, ×1.310 for RNF187-ATG; 34,288,436, 37,044,979, 36,188,616 and 27,632,397 uniquely mapped reads, respectively). Single-library tracks show footprint counts for one condition directly, without subtraction or depth scaling. The WT replete track was smoothed with a 15-nt centered running mean and plotted on a fixed 0–20 scale spanning RNF187. Where WT and RNF187-ATG profiles are overlaid, each trace is divided by its mean across the gene so that the comparison reflects footprint distribution along the transcript. Difference tracks show the depth-scaled starved library minus its replete counterpart at each nucleotide, smoothed with a 15-nt centered running mean; negative values indicate signal lost on starvation.

### Oxygen consumption assays

For all experiments XFe96/XF Pro Cell Culture Microplates were coated with 0.1 mg/mL poly-l-ornithine solution (Sigma #P3655) for 24hrs at 37C. The next day coating was washed off with PBS and 293T cells were seeded at a density of 75,000 cells per well. The mitochondrial oxygen consumption rate was measured using the Seahorse MitoStress Test kit and a Seahorse XF Pro Analyzer following the manufacturer’s protocol (Agilent #103015-100). After the assay, cells were harvested and counted, and all measurements were normalized to cell count.

For sgRNA depletion experiments, 293T cells were seeded in 12-well plates at a density of 150,000 cells per well. The next day the cell media was replaced with media supplemented with 6ug/mL polybrene + 25uL concentrated sgRNA lentiviral stock and the cells were spinfected at 1000xg for 30min at 30°C. 48 hours post-transduction the cells were selected with 1ug/mL of puromycin for 4 days after which cells were ready to be seeded. For drug treatments, cells were treated with 50uM of BD2 or BD-INACT prior to the start of the assay. For leucine starvation experiments cells were grown in replete or leucine-deprived media for 4 hours prior to the beginning of the assay.

### Immunofluorescence and confocal microscopy

For localization imaging experiments in HeLa cells, cells were seeded on glass coverslips in 6-well plates at a density of 150,000 cells/well. The next day cells were transfected with FEM1B, and/or RNF187/TRIM44 constructs using Lipofectamine 3000 (ThermoFisher) according to manufacturer’s instructions. The next day cells were incubated with 20nM MitoTracker Deep Red FM (Thermo Fisher) at 37C protected from light for 1hr prior to fixation. For morphology imaging experiments in 293T cells, cells were seeded on poly-l-ornithine-coated glass coverslips in 12-well plates at a density of 200,000 cells per well. The next day cells were washed once with PBS and media was replaced with either replete, or -Leucine media for 4hrs prior to fixation. For all experiments, cells were fixed in 4% paraformaldehyde diluted in 1x PBS for 15minutes at room temperature. Cells were then permeabilized in 0.1% Triton-X-100 diluted in 1s PBS for 10 minutes, followed by blocking in 3% BSA dissolved in 1xPBS for 30 minutes. Cells were then incubated in primary antibody diluted in blocking buffer for 1 hour at room temperature, washed 3x in PBS, and then incubated in secondary antibody diluted in blocking buffer for another 1 hour at room temperature. Coverslips were mounted on glass slides using Prolong Gold Antifade Reagent (Thermo Fisher) overnight. For experiments that required quantification of mitochondrial morphology, the Mitochondria Analyzer plugin ^83^ in Fiji ^84^ was used as previously described ^38^.

### RT-qPCR

Upon reaching 80% confluency, media was aspirated, cells were washed 2X with dPBS, and either replete media or media lacking leucine was added for three hours. Cells were subsequently harvested and immediately flash frozen. Total RNA was purified using a nucleospin RNA kit (Macherey-Nagel, 740955) following the manufacturer’s instructions. cDNA was generated using a RevertAid First Strand cDNA Synthesis kit (Thermo Fisher Scientific, K1622) and diluted 10-fold for use in qRT-PCR. RT-qPCRs were performed using 2×KAPA SYBR Fast qPCR master mix (Roche, KK4602) on a LightCycler 480 II Instrument (Roche). Fold changes in expression were calculated using the ΔΔCt method.

### Import assay

WT cells expressing MTS-GFP1-10 were previously generated^38^. To generate *ΔRT*-MTS-GFP-1-10 and RNF187^4KR^-MTS-GFP-1-10, *ΔRT* and RNF187^4KR^ cells were seeded onto 6-well plates, transfected with a MTS-GFP-1-10 construct, and selected with 1ug/mL puromycin for 5 days. Afterwards, 300,000 cells were seeded onto 6-well plates and the next days were transfected with 1ug of a GFP11-tagged import cargo using Lipofectamine 3000 (Thermo Fisher) The next day, media was replaced with media containing 1ug/mL doxycycline/24 hours later, import was assessed by flow cytometry. A negative control that consisted of a GFP1-10 cell line with no GFP11 cargo was used for gating purposes. Gating and subsequent import quantification was performed as previously described^38^ using FlowJo.

### Multiple sequence alignments (MSAs)

MSA’s were performed using Clustal Omega ^85^. The FEM1B conservation score was determined by aligning FEM1B human, mouse, rat, bovine, chicken, and frog orthologs. UniProt sequence identifiers are as follows: (species, FEM1 protein, FEM1 accession): human (Homo sapiens, FEM1A, Q9BSK4); human (Homo sapiens, FEM1C, Q96JP0); human (Homo sapiens, FEM1B, Q9UK73); mouse (Mus musculus, FEM1B, Q9Z2G0); rat (Rattus norvegicus, FEM1B, P0C6P7); bovine (Bos taurus, FEM1B, A0ABI0NTK6); chicken (Gallus gallus, FEM1B, Q5ZM55); frog (Xenopus laevis, FEM1B, Q6GPE5).

### Quantification and statistical analysis

All quantifications are presented as mean ± standard deviation or standard error of means as indicated in the figure legends. Significance was determined by two-tailed t tests or one-sample t-tests in Graphpad Prism. ns p > 0.05, *p ≤ 0.05; **p ≤ 0.01; ***p ≤ 0.001, ****p ≤ 0.0001. The number of biological replicates is specified in the corresponding figure legends.

